# Social stress reveals metabolic vulnerability in a Down syndrome mouse model

**DOI:** 10.64898/2026.12.09.772510

**Authors:** Juan Luis Musoles Lleó, Cristina Perez-Ternero, Maria Martínez de Lagran, Yann Herault, Paulina Carriba, Li F. Chan, Mara Dierssen, the GO-DS 21 consortium

## Abstract

**Background:** Down syndrome (DS) is associated with obesity risk and metabolic comorbidities, although the metabolic phenotype is heterogeneous and cannot be explained exclusively by increased body weight. The contribution of environmental factors to this variability remains poorly understood. We hypothesized that diet and psychosocial stress interact with the trisomic background to reveal latent metabolic and BW abnormalities.

**Methods:** Male and female Dp16Yey mice and WT littermates were exposed to a 7-day sex-specific social stress paradigm at 10 weeks of age, followed by control or high-fat diet (HFD) from week 11. Body weight was monitored longitudinally, and corticosterone, energy intake, locomotor activity, glucose regulation, and the Lee index were assessed throughout the study.

**Results:** Dp16Yey mice did not show increased body-weight gain in control conditions. Dp16Yey males displayed lower absolute body weight from juvenile stages compared to WT, but relative body-weight gain during adulthood was similar between genotypes. In females, absolute and relative BW were similar across genotypes. HFD increased body-weight gain in both genotypes, but Dp16Yey males showed an attenuated response compared to WT males. In contrast, Dp16Yey females showed weight gain comparable to WT females upon an obesogenic diet. HFD also revealed altered glucose responses in Dp16Yey mice, indicating that metabolic dysregulation can be dissociated from BW gain.

## Introduction

Metabolic dysfunction is increasingly recognized as a clinically relevant feature in Down syndrome (DS), with increased prevalence of overweight, altered glucose homeostasis, dyslipidemia, and reduced physical activity reported across the lifespan (Dierssen et al., 2020; Aslam et al., 2022; Baksh et al., 2023). Overweight and obesity in DS individuals are also frequently accompanied by pre-diabetes or diabetes during adulthood (Luchsinger et al., 2024). However, the metabolic phenotype of DS is highly heterogeneous and cannot be fully explained by excess body weight alone. This suggests that trisomy 21 may confer an underlying metabolic susceptibility that remains partially compensated under basal conditions and becomes more evident when metabolic homeostasis is challenged.

Individuals with DS develop overweight and obesity at earlier ages than the general population (Rimmer & Yamaki, 2006; Basil et al., 2016; Aslam et al., 2022; Baksh et al., 2023). The additional copy of chromosome 21 disrupts gene dosage and may increase susceptibility to weight gain, diabetes, and insulin resistance (Bertapelli et al., 2016; Krishnan et al., 2026). Other intrinsic factors, including thyroid abnormalities, may also contribute to metabolic alterations in DS (Pierce et al., 2017; Gorini et al., 2024; Nurcan Cebeci et al., 2024). In addition, dietary habits and sedentary behavior are important contributors to weight gain and metabolic dysfunction (Lorenzon et al., 2023; Gomis-González et al., 2026). Nevertheless, these factors do not completely account for the DS metabolic phenotype. DS has been associated with altered insulin and glucose homeostasis (Dierssen et al., 2020), and recent studies indicate that higher body mass index (BMI) does not necessarily correlate with diabetes prevalence, insulin resistance, or abdominal fat (Luchsinger et al., 2024). Thus, metabolic dysfunction in DS may reflect not only constitutive consequences of trisomy but also altered responses to environmental challenges.

Among these environmental factors, the diet is a direct challenge to metabolic homeostasis. Diet-induced obesity (DIO) models are widely used in rodents to investigate susceptibility to weight gain and metabolic dysfunction (Lang et al., 2019). High-fat diets (HFD), containing approximately 45% of calories from fat, or very high-fat diets (VHFD), containing around 60%, are commonly used; with the latter generally producing faster and more severe metabolic alterations (Bastías-Pérez et al., 2020; Speakman, 2019). Interestingly, studies in DS mouse models have not consistently shown increased susceptibility to diet-induced weight gain (Fructuoso et al., 2023; Sarver et al., 2023a; Chen et al., 2026). The Ts65Dn (Davisson, 1990) is a popular mouse model in DS research that exhibits some metabolic alterations without reaching the same degree of weight gain as control mice under obesogenic diets (Fructuoso et al., 2018; Dierssen et al., 2020). In line with these findings, Dp16Yey or Dp16, a mouse model of DS, fed with VHFD showed disrupted glucose homeostasis, but without weight gain like that of control mice (Chen et al., 2026). This apparent paradox suggests that additional factors may interact to govern the metabolic and obesity-related phenotypes observed in DS, as we recently proposed (Musoles et al., 2026). Importantly, while metabolic and body-weight responses to obesogenic diets have been described across DS models, systematic analyses of obesity-related phenotypes remain incomplete and often yield divergent results depending on genetic background, diet composition and experimental design. Overall, these observations suggest that an obesogenic diet alone may not be sufficient to consistently reveal the metabolic vulnerability associated with trisomy, and that additional environmental factors may be required, potentially through mechanisms shared with the cognitive pathways also altered in DS (Musoles et al., 2026).

Psychosocial stressors have been associated with obesity development and aberrant glucose regulation in humans (Tomiyama, 2019; Steptoe & Frank, 2023; Sharma et al., 2022; Ingrosso et al., 2023; Munir & du Toit, 2024). Stress activates the hypothalamic-pituitary-adrenal axis (HPA), elevating cortisol levels, which in turn promote overeating with a preference for energy-dense foods, as well as metabolic dysregulation (Oliver & Wardle, 1999; Scott et al., 2012; Hryhorczuk et al., 2013; Hacket & Steptoe, 2017; Hill et al., 2022). However, in DS, the relationship between cortisol oscillations and HPA axis regulation remains unclear (Pitchford et al., 2019), even though altered sensitivity to psychosocial environments has been proposed as a potential contributor to metabolic susceptibility in DS.

In experimental animals, stress also alters body-weight regulation. Acute or physical stressors such as pain or restraint frequently produce transient weight loss (Jeong et al., 2013; Laux-Biehlmann et al., 2016); whereas chronic or sub-chronic social stress can promote hyperphagia and weight gain (Tamashiro et al., 2007; Goto et al., 2014; Francois et al., 2022), as well as hyperglycemia (Carneiro-Nascimento et al., 2020; Liu et al., 2024; Meijboom et al., 2024). Nevertheless, DS models display altered social activity. Ts65Dn shows aberrant social learning (Powers et al., 2018) and sensitivity to the social environment (Sierra et al., 2021). Although there is no evidence suggesting social abnormalities in Dp16Yey, the extra genetic dosage could contribute to altered social behavior and potentially to increased sensitivity to social stress. Thus, the interaction between social stress and obesogenic environments could be relevant in DS. Importantly, these effects may depend on the nutritional context, suggesting that psychosocial stress and high-fat diets can interact in determining metabolic outcomes. This interaction may be particularly relevant in DS, where altered gene dosage could modify the physiological response to environmental stress.

To investigate this possibility, the proper selection of the DS mouse model is key. The widely used Ts65Dn mouse reproduces several DS-related phenotypes, including cognitive and metabolic abnormalities, but carries additional triplicated genes that are not orthologous to human chromosome 21 (Gupta et al., 2016; Herault et al., 2017). The Dp(16Lipi-Zbtb21)1Yey (Dp16Yey or Dp16; Li et al., 2007) model carries a 22.9Mb duplication of mouse chromosome 16 between the lipase member I (lipi) gene and the zinc finger protein 295 (Zfp295) gene, and recapitulates several phenotypes associated with trisomy 21, including systemic metabolic dysfunction. Recent works indicate that Dp16Yey mice display altered glucose and lipid metabolism and sex-dependent responses to obesogenic environments (Tolu et al., 2025; Chen et al., 2026; Dunn et al., 2026), supporting its use for investigating how gene dosage interacts with environmental challenges to shape metabolic phenotypes. In our work, social stress was induced using ethologically relevant paradigms based on social hierarchy. The visible burrow system (VBS) was used to model social stress in males. This artificial system mimics the natural context and allows hierarchical interactions and dominance relationships among animals, identifying the dominant and subordinates (Blanchard et al., 1995). In the subordinates, this social stress produces an increase in food intake and weight gain (Tamashiro et al., 2006, 2007). For females, where traditional dominance-driven stress paradigms are less suitable (Williamson et al., 2019; Smith-Osborne et al., 2023), the Eco-HAB was used. This approach provides a naturalistic context for the development of a social hierarchy with minimal experimenter intervention (Puścian et al., 2016). Eco-HAB is thus a relevant social paradigm for females that would bring understanding of social interactions in DS models (Chen et al., 2026).

In this study, we hypothesize that Dp16Yey mice harbor a latent metabolic vulnerability that may remain partially compensated under basal conditions or even under an obesogenic diet alone but becomes more evident when metabolic homeostasis is additionally challenged by psychosocial stress. To evaluate this, we studied longitudinal body weight (BW) trajectories, energy intake, locomotor activity, adiposity-related measures, and glucose homeostasis in male and female Dp16Yey under basal conditions and after exposure to high-fat diet with and without social stress, based on the experimental pipeline designed by the GO-DS 21 consortium (Selloum et al., 2026). This approach was designed to determine whether trisomy sensitizes mice to environmental drivers of obesity, such as social stress.

## Materials and Methods

### Experimental design

To investigate the interaction between gene dosage and environmental factors affecting BW and metabolic regulation, we used a DS mouse model, the Dp(16Lipi-Zbtb21)1Yey (Dp16Yey), in a longitudinal experimental pipeline following the guidelines of the GO-DS 21 consortium (Selloum et al., 2026). Male and female Dp16Yey and wild type (WT) littermates were monitored from 5 to 30 weeks. Body weight (BW) was recorded weekly throughout the study.

At week 10, mice assigned to the stress condition were exposed to a 7-day social stress paradigm, while control animals remained under non-stressed conditions. Plasma corticosterone was measured before stress exposure at week 9 and immediately after completion of the stress paradigm at week 11. At week 11, mice were assigned to a control diet (CD) or a 45% kcal high-fat diet (HFD; Research diets, D12451i) until week 30, when necropsy was performed.

To characterize changes in energy balance, energy intake and locomotor activity were assessed at weeks 9, 11, and 18. Glucose homeostasis was evaluated using an oral glucose tolerance test (OGTT) at week 20 and an intraperitoneal insulin sensitivity test (IPIST) at week 22. Figure 1 depicts the experimental design followed in this study.

**Figure 1.**
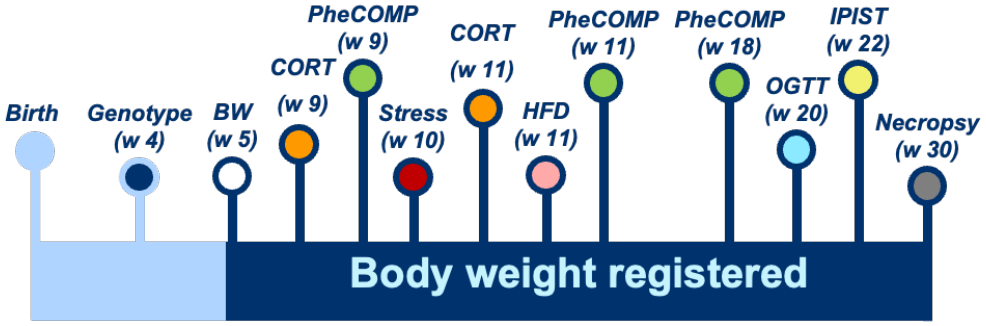
Experimental pipeline. Body weight (BW) was recorded weekly throughout the study starting at week 5. Social stress exposure was performed for 7 days starting at week 10. Dietary assigment was done at week 11. Plasma corticosterone levels (CORT) were measured at week 9 and 11. Energy intake and locomotor activity (PheCOMP) were recorded at weeks 9, 11 and 18. Metabolic measurements, OGTT and IPIST were evaluated at weeks 20 and 22, respectively. Animals were sacrificed at week 30.

### Animals

#### Dp16Yey

B6.129S7-Dp(16Lipi-Zbtb21)1Yey/J (Dp16Yey, Li et al., 2007) male mice were crossed with C57BL/6J WT females. Founder animals were obtained from The Jackson Laboratory (Dp16Yey RRID: IMSR_JAX:013530, WT RRID: IMSR_JAX:000664). Mice were bred and housed at the animal facility of the Barcelona Biomedical Research Park (PRBB, Barcelona, Spain, EU). Our work followed the “Three Rs” replacement, reduction, and refinement principles. All animal procedures met the guidelines of the Spanish law (32/2007) and European Community Directive 2010/63/EU. Procedures followed international standards (NIH Standards for Use of Laboratory Animals, A5388-01), and were approved by the local ethics committee (Comité Ético de Experimentación Animal del PRBB, CEEA-PRBB; MDS-18-0040-P1), under permissions A/ES/05/I-13 and A/ES/05/14. Experimenters were blinded to genotypes. Genotyping: For genotyping, ear-snip samples from postnatal days 21 to 25 were processed to obtain genomic DNA. Genotyping was performed by PCR using the following primers: Dp16Yey mutant band (355 base pairs) OIMR15357 5’-CTGCCAGCCACTCTAGCTCT-3’ and OIMR15358 5’-AATTTCTGTGGGGCAAAATG-3’; Dp16Yey control band (324 base pairs) OIMR8545 5’-AAAGTCGCTCTGAGTTGTTAT-3’ and OIMR8546 5’-GGAGCGGGAGAAATGGATATG-3’.

#### Housing and manipulation

Mice were housed in groups of 2 to 4 in 156 x 369 x 132 mm cages under standard conditions (temperature of 22 ± 1 °C, humidity at 55 ± 10%, and a 12-hour light/dark cycle at 400 lux from 8:00 to 20:00) with ad libitum access to food and water. Sawdust and nesting material were changed weekly, at least 24 h before or after experimental procedures to minimize experimenter-induced stress. To reduce handling-related stress, mice were habituated to handling for 3 min in three consecutive sessions prior to each novel manipulation.

For longitudinal BW characterization, mice were housed two per cage, with genotypes balanced across cages. BW was registered weekly from 5 to 30 weeks of age. The BW gain was calculated as the percentage increase, using week 10 as baseline:

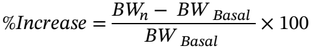

Where BW_n_ is the BW at a given experimental week n, and BW_Basal_ represents BW at week 10, which is the week immediately before stress exposure and dietary intervention. For determining the Lee index as a body-size adjusted weight to length, we measure the animals at 30 weeks and use the following formula:

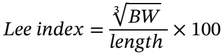

### Diet

After weaning (at postnatal day 21), mice were maintained on Rat and Mouse No.1 Maintenance diet (RM1, 14.74MJ/kg, Special Diets Services), which we used as control diet (CD). At week 11, animals were assigned to either CD or a 45% fat/kcal high-fat diet (HFD, D12451i, Research Diets). Assigned diets were maintained until week 30.

### Energy intake and locomotor activity

Energy intake and spontaneous locomotor activity were recorded for 24 h at weeks 9, 11, and 18 of age, using the PheCOMP system (Harvard Apparatus). This system enables longitudinal tracking of both food intake and locomotor activity. Animals were individually housed in the monitoring chambers during each recording session.

Food intake was calculated from the amount of food consumed during the 24-h recording period and converted to energy intake using the energy density of the corresponding diet. Energy intake was subsequently normalized to BW, and expressed as kJ/g, where g refers to BW before starting the measurements. Spontaneous locomotor activity was represented as the total distance traveled in m during the 24 h of the experiment.

### Stress protocol and corticosterone evaluation

Before the dietary assignment, mice allocated to the stress condition were subjected to social stress for one week, starting at week 10. Non-stressed controls were not exposed to the social stress paradigm, but were subjected to the same experimental handling.

We used the Visible Burrow System (VBS, Blanchard et al., 1995) for males and the Eco-HAB (Puścian et al., 2016) for females. In both paradigms, the groups consisted of 8-10 unfamiliar animals, balancing the genotypes as closely as possible, and with food and water ad libitum.

The VBS apparatus consisted of a rectangular acrylic chamber with three burrow chambers located behind a barrier wall. A black wall separates the burrow area from the open arena where food and water are available, and the chambers are connected to the open arena via Plexiglas tubes. Social organization and hierarchy formation emerged during group housing within the VBS.

The Eco-HAB consisted of four compartments connected by tunnels equipped with RFID detectors on both sides. Two of the chambers contained water and food dispensers. To enable automated tracking of individual activity, chamber occupancy, and social interactions, RFID transponders were implanted into the females approximately two weeks before the experiment.

Blood samples were collected from non-fasted mice to evaluate corticosterone and test whether we stressed the mice. Blood was obtained from the maxillary vein before stress exposure at week 9 and immediately after the stress protocol at week 11 (collected 4 h after the start of the light cycle). At the time of extraction, mice were being fed CD. Corticosterone was quantified from plasma using a commercial enzyme immunoassay kit (Corticosterone ELISA kit, ADI-900-097; Enzo Life Sciences), following the manufacturer’s instructions.

### Metabolic measurements

#### Oral glucose tolerance test

The oral glucose tolerance test (OGTT) was performed at 20 weeks of age to measure glucose regulation after oral glucose challenge. Mice were fasted for 15 h before testing. The glucose solution was administered via oral gavage at a dose of 2 g/kg body weight. Blood glucose levels were measured immediately before glucose administration (0 min) and at 15, 30, 60, 90, and 120 minutes, using a blood glucose monitor (Accu-Chek, Roche Diagnostics).

#### Intraperitoneal insulin sensitivity test

The intraperitoneal insulin sensitivity test (IPIST) was performed at 22 weeks of age to determine the glycemic response to exogenous insulin. IPISTs were conducted during the light phase, and mice were fasted for 4 h before testing.

Human insulin (Humulin, Lilly Cat# C.N 710008.9) was prepared in a solution containing 0.8 mg/mL Bovine Serum Albumin (BSA, Sigma A7906), and NaCl 129 mM (adjusted with 10 N HCl to pH = 4). After a 4-h fast, basal glucose levels were recorded (t=0 min), and mice weighing > 35 g received 1 IU/kg, while ≤ 35 g received 0.5 IU/kg of intraperitoneal insulin. Blood glucose levels were measured after insulin injection at 15, 30, 45, 60, and 90 min using a glucose monitor (Accu-Chek, Roche Diagnostics). Baseline glucose values were analyzed separately from those obtained for the OGTT because the fasting duration differed between the two tests. For the IPIST, the fasting time was reduced to 4 h to prevent seizures and death due to the effects of the insulin injection.

### Statistical analysis

Statistical analyses were performed with GraphPad Prism (version 10.3.1). Data are reported as mean ± SEM; p-values < 0.05 were considered statistically significant.

For longitudinal measures, including BW; percentage of BW gain; OGTT; and IPIST, repeated-measures ANOVA or mixed-effects model were used as appropriate, with time as the within-subject factor and genotype (WT vs Dp16Yey), diet (CD vs HFD), and stress (control vs stress) as between-subject factors, according to the specific comparison. Mixed-effects models fitted by restricted maximum likelihood (REML) were used when repeated measurements were missing.

For analyses specifically examining the effect of stress within a dietary condition, CD and HFD groups were analyzed separately, with genotype and stress included as between-subject factors. Where the effect of diet was directly investigated, diet was included as an additional between-subject factor.

For measurements obtained at individual time points, including energy intake, locomotor activity, basal glucose, and the Lee index, two- or three-way ANOVA was performed as appropriate, with genotype, diet, and/or stress as between-subject factors. Significant effects were followed by Šídák’s or Tukey’s post-hoc tests where indicated. Assumptions of normality (Shapiro-Wilk) and homoscedasticity (Levene) were tested. Pairwise difference comparisons and significance thresholds are specified in figure legends.

## Results

### Dp16Yey mice did not show increased body weight gain under basal conditions

Growth delay is a common feature in human trisomy 21 (Arnell et al., 1996; Kimura et al., 2003) and has also been described in DS mouse models, which frequently show reduced body size during development (Escorihuela et al., 1995; Ferrés et al., 2016; Colvin et al., 2023). We, therefore, first characterized body weight (BW) trajectories in Dp16Yey mice from early postnatal stages (from week 5 to 10) to determine whether the model displayed an intrinsic alteration in weight gain during early growth.

At postnatal week 5, both male and female Dp16Yey mice had lower BW compared to WT littermates (**Figure 2**). In males, this difference persisted throughout the juvenile period with a significant overall genotype effect (two-way repeated measures ANOVA, F_1,78_ = 25.82, p < 0.0001) and significant differences at individual time points (post-hoc, week 5, 6 and 10 p < 0.0001; week 7 p = 0.0008; week 8 p = 0.0106; week 9 p = 0.0141) (**Figure 2A**). In females, a smaller overall genotype effect was detected (F_1,50_ = 4.532, p = 0.0382), although post-hoc differences were restricted to the earliest time point (p = 0.0181) (**Figure 2B**). These results indicate an early lower body weight in Dp16Yey mice that is more noticeable in males than in females.

**Figure 2.**
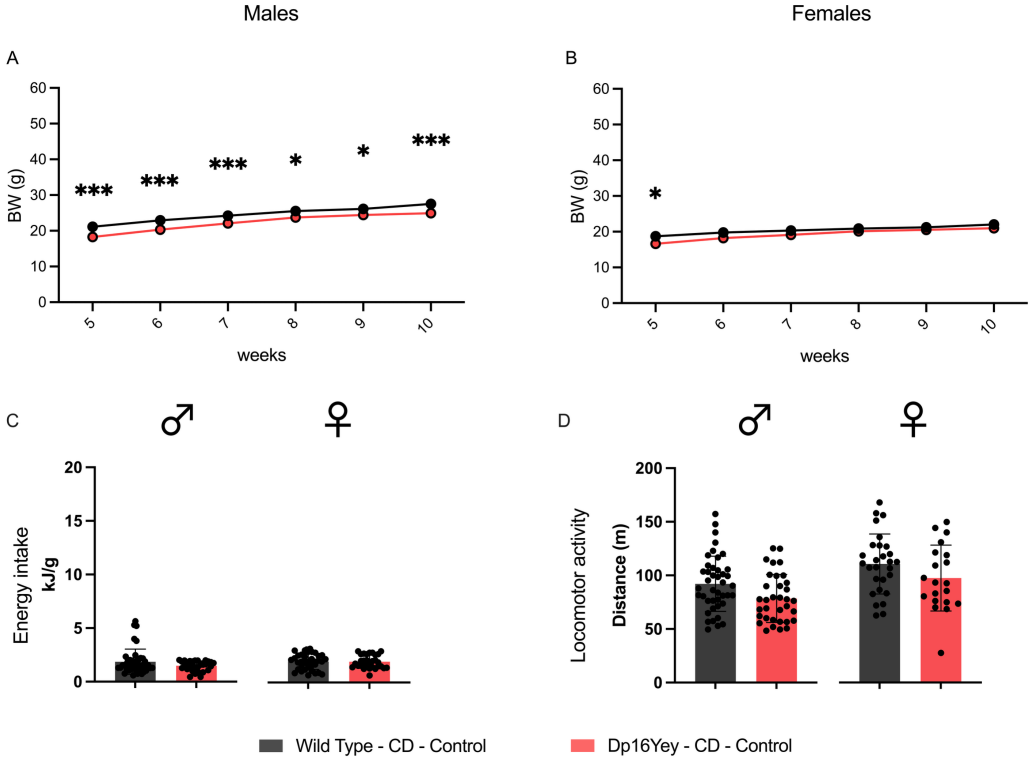
Dp16Yey body weight evolution, energy intake and locomotor activity during juvenile growth. Body weight was monitored from 5 to 10 weeks of age in males **(A)** and females **(B)** WT (black) and Dp16Yey (red) mice. Data are shown as mean (dots) ± SEM (shaded area). Energy intake **(C)** and locomotor activity **(D)**, at 9 weeks. Data are shown as mean (dots) ± SEM. Sample sizes are reported in supplementary table 1. Statistical analysis was performed using two-way repeated-measures ANOVA followed by Šídák’s post-hoc multiple comparisons indicated at the given time point as: * p < 0.05, *** p < 0.001.

We evaluated energy intake and locomotor activity at week 9 to understand the energy balance changes that could explain BW progression (**Figure 2C, D**). However, the two-way ANOVA did not detect significant differences for either genotype or sex. This suggests that the BW progression detected in the initial weeks is independent of food intake or mobility behavior.

**Table 1.** Mean Lee index values in males and females at 30 weeks. Data are mean ± SEM. Three-way ANOVA followed by Tukey’s post-hoc (p < 0.05), where * stress effect, # diet effect, and $ genotype effect.

|  | Lee index (males) | Lee index (females) |
|---|---|---|
| WT-CD-Control | **3.43 ± 0.064<sup>#</sup>** | **3.27 ± 0.046<sup>#</sup>** |
| Dp16Yey-CD-Control | **3.26 ± 0.054<sup>#</sup>** | 3.46 ± 0.093 |
| WT-CD-Stress | **3.30 ± 0.060<sup>#</sup>** | **3.28 ± 0.034<sup>#</sup>** |
| Dp16Yey-CD-Stress | **3.34 ± 0.03<sup>#</sup>** | **3.32 ± 0.029<sup>#</sup>** |
| WT-HFD-Control | **3.77 ± 0.051<sup>#, \$</sup>** | **3.53 ± 0.038<sup>#</sup>** |
| Dp16Yey-HFD-Control | **3.56 ± 0.043<sup>#, \$</sup>** | **3.45 ± 0.072\*** |
| WT-HFD-Stress | **3.68 ± 0.062<sup>#</sup>** | **3.75 ± 0.069<sup>#</sup>** |
| Dp16Yey-HFD-Stress | **3.68 ± 0.029<sup>#</sup>** | **3.74 ± 0.08\*<sup>#</sup>** |

To evaluate whether this difference in BW progression was maintained in adulthood under basal conditions (non-stressed, CD-fed), BW and relative BW (% increase) were followed in a subset of mice from week 10 to week 30 (**Figure 3**). We evaluated the relative % increase in BW to adjust the weight differences observed at week 10 between WT and Dp16Yey.

**Figure 3.**
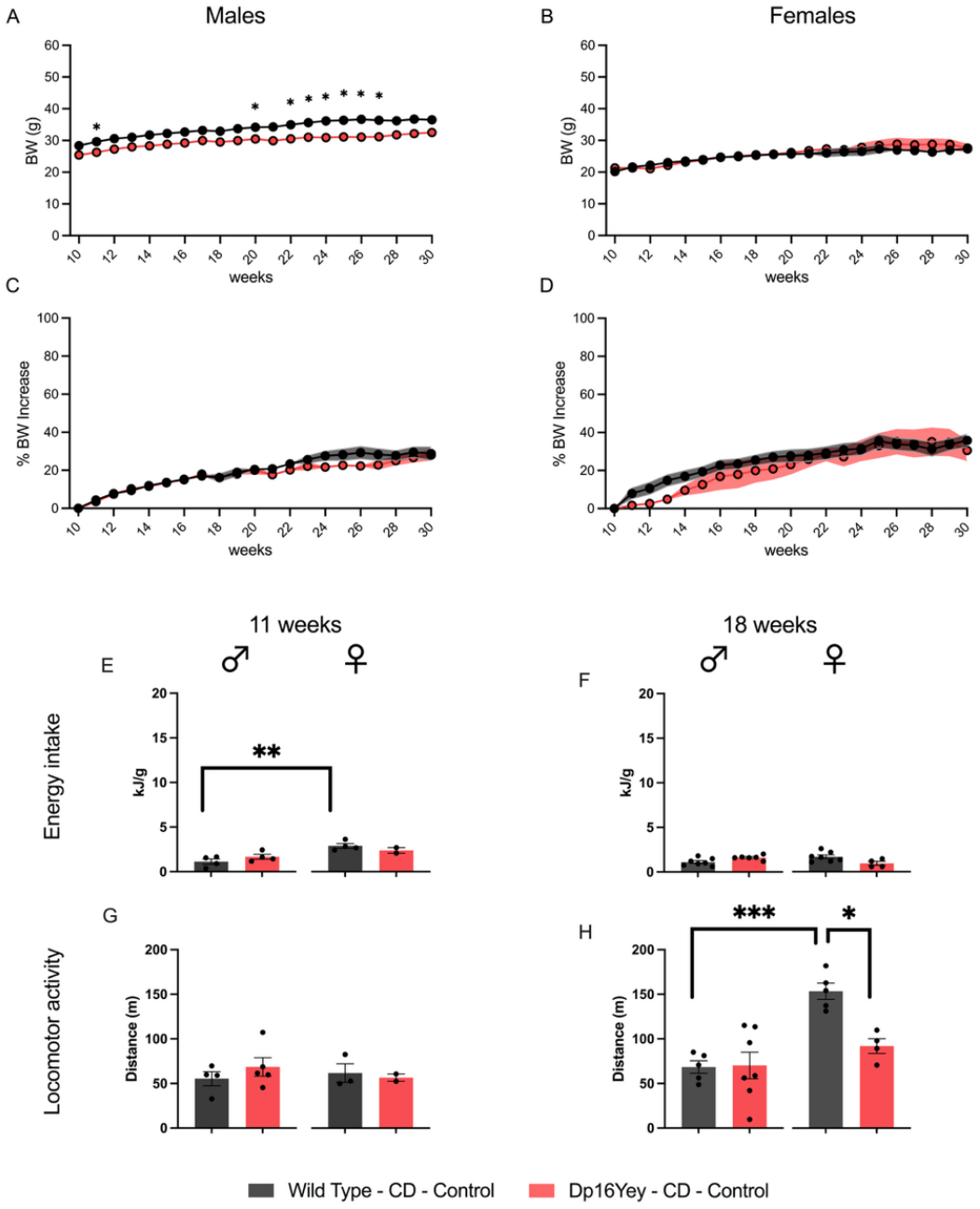
Body weight progression, energy intake and locomotor activity in WT and Dp16Yey under control diet (CD). Body weight (BW) over time, **(E-F)** energy intake and **(G-H)** locomotor activity in WT (black) and Dp16Yey mice (red) under control diet. **(A)** BW over time in males. **(B)** BW over time in females. **(C)** Percentage of change in BW relative to baseline (week 10) in males, and **(D)** in females. Data are presented as mean (dots) ± SEM (shaded area). Statistical analysis of BW trajectories **(A-D)** was performed using three-way repeated measures ANOVA followed by Šídák’s multiple comparisons test, *p < 0.05 vs WT at the same time point. **(E)** Energy intake at 11 weeks and **(F)** at 18 weeks. **(G)** locomotor activity at week 11; and **(H)** locomotor activity at week 18. Data are presented as mean ± SEM, where dots represent the animals analyzed. Two-way ANOVA, Tukey post-hoc in energy intake and locomotor activity *p < 0.05, **p < 0.001, ***p<0.0001. Sample sizes are reported in supplementary table 1.

We detected a significant genotype x sex interaction effect (F_1,23_ = 7.298, p = 0.0127). In the post-hoc analysis, we observed that males had higher BW in both genotypes (**Figure 3A, B**). Moreover, Dp16Yey males maintained a lower absolute BW compared to WT controls across adulthood (**Figure 3A**). At week 30, mean BW was 36.53 g in WT and 32.5 g in Dp16Yey males (representing 11.03% lower mean BW). In contrast, absolute BW did not differ significantly between genotypes in females (**Figure 3B**; two-way RM ANOVA F_1,10_ = 0.1585, p = 0.6989), reaching 27.33 g in WT and 27.83 g in Dp16Yey female mice at week 30.

Despite the lower absolute BW observed in Dp16Yey males, relative BW gain from week 10 onward was comparable between genotypes (**Figure 3C**). This indicates that although the BW is lower in Dp16Yey, the weekly gain in BW is comparable between Dp16Yey and WT, with no significant genotype effect. Similarly, relative body-weight gain did not differ significantly between female WT and Dp16Yey mice (**Figure 3D**).

Together, these results indicate that Dp16Yey mice do not show an intrinsically increased rate of body-weight gain under control conditions. Although Dp16Yey males remain lighter than WT mice, their relative weight gain during adulthood is comparable, while females show similar absolute and relative BW trajectories between genotypes. Thus, the Dp16Yey genotype alone does not produce an overt increased susceptibility to weight gain under basal conditions, supporting the subsequent evaluation of whether this vulnerability becomes apparent following environmental challenge.

We next evaluated the energy intake and spontaneous locomotor activity at week 11 and 18 to determine their contribution to the body-weight trajectories observed under control diet conditions (**Figure 3E-H**). We detected a sex effect in energy intake at week 11 (F_1,10_ = 16.65, p = 0.0022), and this was higher in WT females than WT males (Tukey post-hoc analysis, p = 0.0046; **Figure 3E**). However, at week 18, although we detected an interaction between sex and genotype (F_1,20_ = 11.32, p = 0.0031), there were no differences between groups in the post-hoc analysis (**Figure 3F**). Locomotor activity was similar across genotypes and sexes at week 11 (**Figure 3G**). At week 18, we detected genotype effect (F_1,17_ = 6.710, p = 0.0191), sex effect (F_1,17_ = 19.21, p = 0.0004), and interaction sex x genotype (F_1,17_ = 5.995, p = 0.0255), and female WT had increased locomotor activity than Dp16Yey (WT: 153.56 m versus Dp16Yey: 92.05 m; Tukey post-hoc p = 0.0182), and than WT males (WT: 68.44 m; p = 0.0007) (**Figure 3H**).

Overall, sex-dependent differences in energy intake and locomotor activity were detected at specific time points but did not consistently parallel the body-weight trajectories. In males, Dp16Yey mice showed similar energy intake and locomotor activity despite maintaining a lower BW than WT mice. However, female WT showed increased energy intake than male WT at week 11 that was not observed at week 9 and 18. In females, the increase in locomotor activity in WT at week 18 was not paralleled by a corresponding reduction in BW or relative body-weight gain. However, WT distance traveled increased when compared with previous weeks, while Dp16Yey females were similar to those observed at week 9 and 11. Therefore, alterations in energy intake and spontaneous locomotor activity alone do not appear sufficient to account for the body-weight phenotype observed in Dp16Yey mice under control conditions. Together with the BW trajectories, these findings indicate that Dp16Yey mice do not show increased body-weight gain under control conditions. Thus, the basal phenotype of Dp16Yey mice does not reveal a susceptibility to increased weight gain, supporting the evaluation of whether such vulnerability emerges following environmental stressors and a high-fat diet regimen.

### High-fat diet induced sex- and genotype-dependent body-weight changes in Dp16Yey mice

Because we did not detect alterations in relative body weight gain under the control diet (CD) (basal conditions), we investigated whether an obesogenic challenge could produce increased BW gain in Dp16Yey mice. We monitored BW gain in both sexes in a subset of genotype-balanced groups from 10 to 30 weeks of age under CD or high-fat diet (HFD), along with energy intake and locomotor activity at selected time points (**Figure 4**).

**Figure 4.**
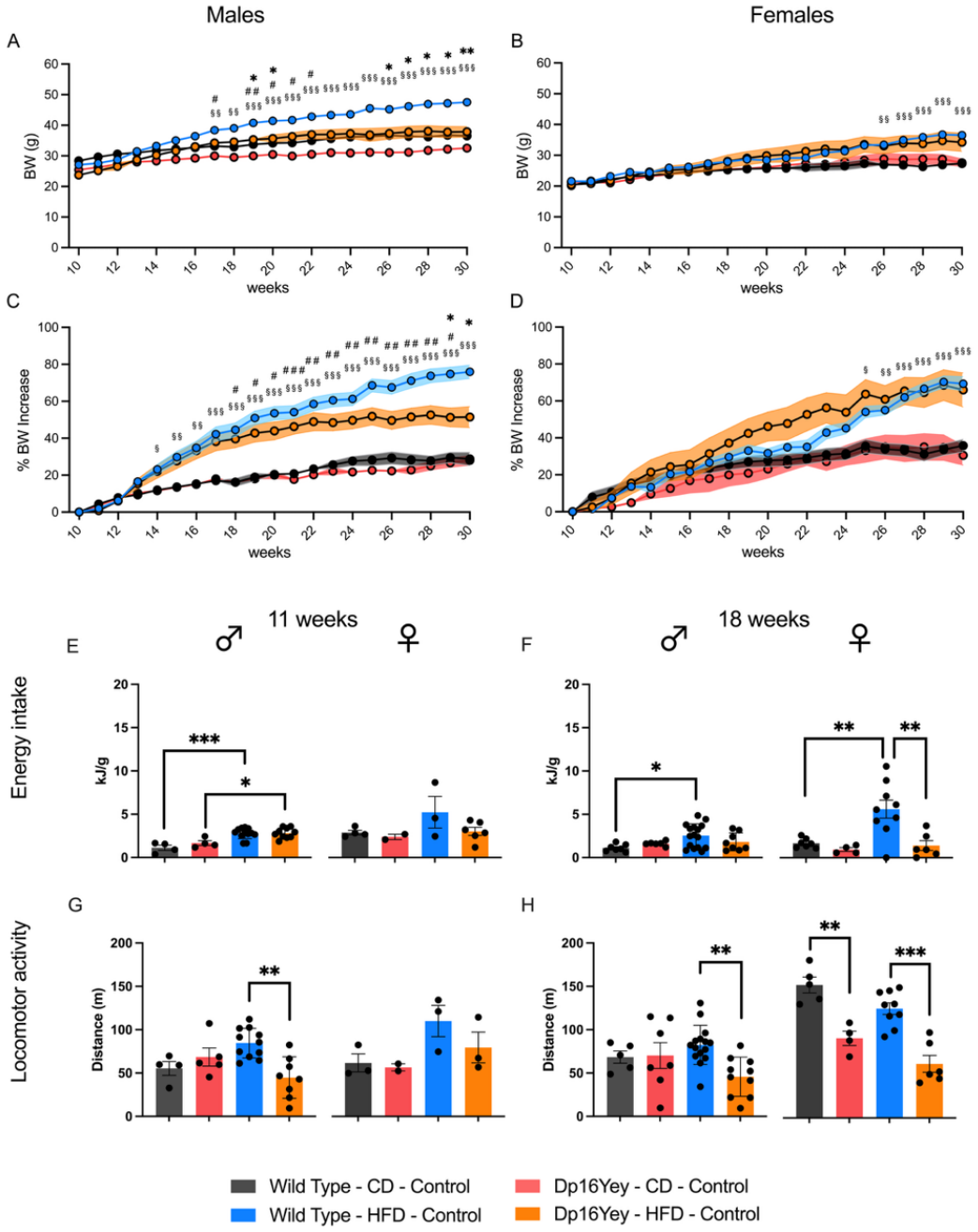
Body weight progression, energy intake and locomotor activity in WT and Dp16Yey mice under control diet (CD) or high-fat diet (HFD). **(A-D)** Body-weight progression under control diet (CD) or high-fat diet (HFD). Absolute BW is shown in males **(A)** and females **(B)**, and percentage BW changes relative to week 10 in males **(C)** and females **(D)**. Diet intervention started at week 11 (baseline defined as week 10). WT mice are shown in black (CD) and blue (HFD), and Dp16Yey mice in red (CD) and orange (HFD). Data are presented as mean (dots) ± SEM (shaded area). Statistical analysis was performed using three-way repeated measures ANOVA followed by Šídák’s multiple comparisons test: *p < 0.05, **p < 0.01 for genotype under HFD; #p < 0.05, ##p < 0.01 for diet in Dp16Yey; §p < 0.05, §§p < 0.01, §§§p < 0.001, §§§§p < 0.0001 for diet in WT. Energy intake at **(E)** week 11 and **(F)** week 18. Locomotor activity at **(G)** week 11 and **(H)** week 18. After two-way ANOVA, we performed Tukey post-hoc analysis: *p < 0.05, **p < 0.01, ***p < 0.001. Sample sizes are indicated in supplementary table 1. For clarity, differences observed in Figure 3, although present, are not represented.

In males, HFD increased BW in both genotypes (**Figure 4A**). Three-way RM ANOVA revealed significant effects of diet (F_1,38_ = 22.88, p < 0.0001), and genotype (F_1,38_ = 22.06, p < 0.0001), but no genotype x diet interaction (F_1,38_ = 0.5672, p = 0.4560). At week 30, WT-HFD reached a BW of 47.53 g, whereas Dp16Yey-HFD mice reached 37.89 g (representing 20.28% lower mean BW) (**Figure 4A**). Compared with the CD, the consumption of HFD represents an increase of 30.11% in BW in WT; while in Dp16Yey, the ingestion of HFD increases only 16.58% of the BW. Because the genotypes differed in absolute BW before dietary intervention, we also examined relative body-weight change from the week-10 baseline (**Figure 4C**). Relative BW was significantly increased by diet (F_1,38_ = 53.63, p < 0.0001), whereas the overall genotype effect (F_1,38_ = 3.248, p = 0.0795), and genotype x diet interaction (F_1,38_ = 1.391, p = 0.2455) were not significant. Nevertheless, the trajectories diverged at later time points, with WT-HFD showing greater relative BW gain than Dp16Yey-HFD at weeks 29 and 30. Upon HFD, relative BW increase from week 10 to 30 reached 75.92% in WT and 51.42% in Dp16Yey, compared to 28.82% and 28.05%, respectively, under CD (**Figure 3C**). Thus, although HFD increased BW in Dp16Yey males, the magnitude of the response was attenuated compared with WT males.

In females, HFD also increased absolute BW with a significant diet effect (F_1,26_ = 7.909, p = 0.0092), but neither genotype (F_1,26_ = 0.01017, p = 0.9204) nor genotype × diet (F_1,26_ = 0.1394, p = 0.7119) had any effect. At 30 weeks, mean BW reached 36.82 g in WT-HFD, and 34.24 g in Dp16Yey females (**Figure 4B**). A similar pattern was observed after normalization to week 10 (**Figure 4D**). Relative BW increase was significantly affected by diet (F_1,26_ = 16.13, p = 0.0004), but not genotype (F_1,26_ = 0.09184, p = 0.7643) or genotype x diet interaction (F_1,26_ = 1.595, p = 0.2178). Relative BW increase from week 10 to 30 reached 69.32% in WT-HFD and 65.95% in Dp16Yey-HFD females, compared with 35.77% and 30.50%, respectively, under CD. Thus, unlike males, Dp16Yey females showed an HFD-induced BW response similar to that of WT females.

We next examined whether energy intake and spontaneous locomotor activity followed these HFD-induced BW changes (**Figure 4E-H**). At week 11, HFD significantly increased energy intake in males (**Figure 4E**; diet effect: F_1,26_ = 32.46, p < 0.0001). Post-hoc analysis confirmed increased energy intake under HFD in both WT (p = 0.0003) and Dp16Yey (p = 0.0158). At week 18, a smaller but significant diet effect was detected (F_1,33_ = 4.733, p = 0.0368), without effects of genotype (F_1,33_ = 0.08606, p = 0.7711) or genotype x diet interaction (F_1,33_ = 2.675, p = 0.1115). WT-HFD showed higher energy intake than WT-CD (p = 0.0273), whereas Dp16Yey did not differ significantly from Dp16Yey-CD (p = 0.9847) (**Figure 4F**).

Male locomotor activity also differed according to genotype and diet. At week 11 (**Figure 4G**), we detected a significant genotype x diet interaction (F_1,24_ = 10.24, p = 0.0038), without significant effects of genotype or diet (genotype: F_1,24_ = 2.570, p = 0.1220; diet: F_1,24_ = 0.1099, p = 0.7432). Dp16Yey-HFD traveled significantly shorter distances than WT-HFD (44.822 m versus 84.540 m; Tukey’s post-hoc, p = 0.0016). A similar pattern was maintained at week 18 (**Figure 4H**), when a significant interaction between diet and genotype was again observed (F_1,33_ = 4.331, p = 0.0453). As in week 11, at week 18, WT fed with HFD traveled 82.491 m, compared to 45.776 m for the Dp16Yey-HFD mice (p = 0.0075) (**Figure 4H**). Thus, under HFD, Dp16Yey males showed consistently lower spontaneous locomotor activity than WT mice despite their smaller increase in BW.

In females, we did not detect significant effects of diet, genotype, or their interaction on energy intake at week 11 (**Figure 4E**). At week 18, however, energy intake was influenced by diet (F_1,22_ = 7.099, p = 0.0142), genotype (F_1,22_ = 8.902, p = 0.0068), and their interaction (F_1,22_ = 4.413, p = 0.0473) (**Figure 4F**). Post-hoc analysis showed increased energy intake in WT-HFD compared with WT-CD females (p = 0.0043), whereas WT-HFD females also showed higher intake than Dp16Yey-HFD females (p = 0.0035) (**Figure 4F**). Thus, despite similar HFD-induced BW gain between genotypes, increased energy intake at this time point was primarily evident in WT females.

Female locomotor activity did not differ between groups at week 11 (**Figure 4G**). However, at week 18, significant effects of diet (F_1,20_ = 10.33, p = 0.0043) and genotype (F_1,20_ = 50.19, p < 0.0001) were detected. Dp16Yey females traveled a shorter distance than WT females under both CD (p = 0.0014) and HFD (p < 0.0001), as seen in Tukey post-hoc analysis (**Figure 4H**).

We tested metabolic responses using the Oral Glucose Tolerance Test (OGTT) and the Intraperitoneal Insulin Sensitivity Test (IPIST), and they differed between Dp16Yey and WT upon HFD. In males, OGTT response showed a significant effect of diet (F_1,36_ = 27.47, p < 0.0001). Glucose levels were significantly increased in HFD compared to CD in both WT and Dp16Yey males (**Figure 9A**). In contrast, we did not detect a significant effect of diet in the IPIST (**Figure 9D**). In females, however, diet did not affect either the OGTT response (**Figure 9G**) or the IPIST (**Figure 9J**). This suggests a sex-specific effect in Dp16Yey which appeared to be independent of BW.

Overall, HFD increased body-weight gain in both genotypes and sexes, but the magnitude and associated energy-balance responses differed. In males, Dp16Yey mice showed attenuated HFD-induced BW gain compared with WT mice despite reduced locomotor activity under HFD, while the sustained increase in energy intake observed in WT males was less evident in Dp16Yey males. In females, HFD-induced weight gain was similar between genotypes even though Dp16Yey females showed lower energy intake and reduced locomotor activity at week 18. Therefore, differences in food intake and spontaneous activity alone do not fully explain the genotype-dependent BW responses to HFD, suggesting that possible metabolic abnormalities could be driving weight gain. Indeed, males had a similar OGTT response under CD, but HFD increased the glucose peak and reduced clearance from the bloodstream in Dp16Yey, revealing latent metabolic abnormalities. Regarding the females, the glucose peak in Dp16Yey was higher than in WT under CD in the OGTT, despite reduced weight gain. In both sexes, the diet did not alter the IPIST response. Interestingly, these metabolic abnormalities occurred without increased weight gain in Dp16Yey, substantiating a latent metabolic vulnerability.

### Social stress modified body-weight responses to dietary challenge in Dp16Yey mice

To investigate the effects of social stress on weight development in Dp16Yey mice, we used ethologically relevant social paradigms: males were exposed to the visible burrow system (VBS) (**Figure 5A**) (Blanchard et al., 1995) and females to the Eco-HAB (**Figure 5B**) (Puścian et al., 2016) for seven days at week 10. After stress exposure, animals were assigned to a CD or HFD diet.

**Figure 5.**
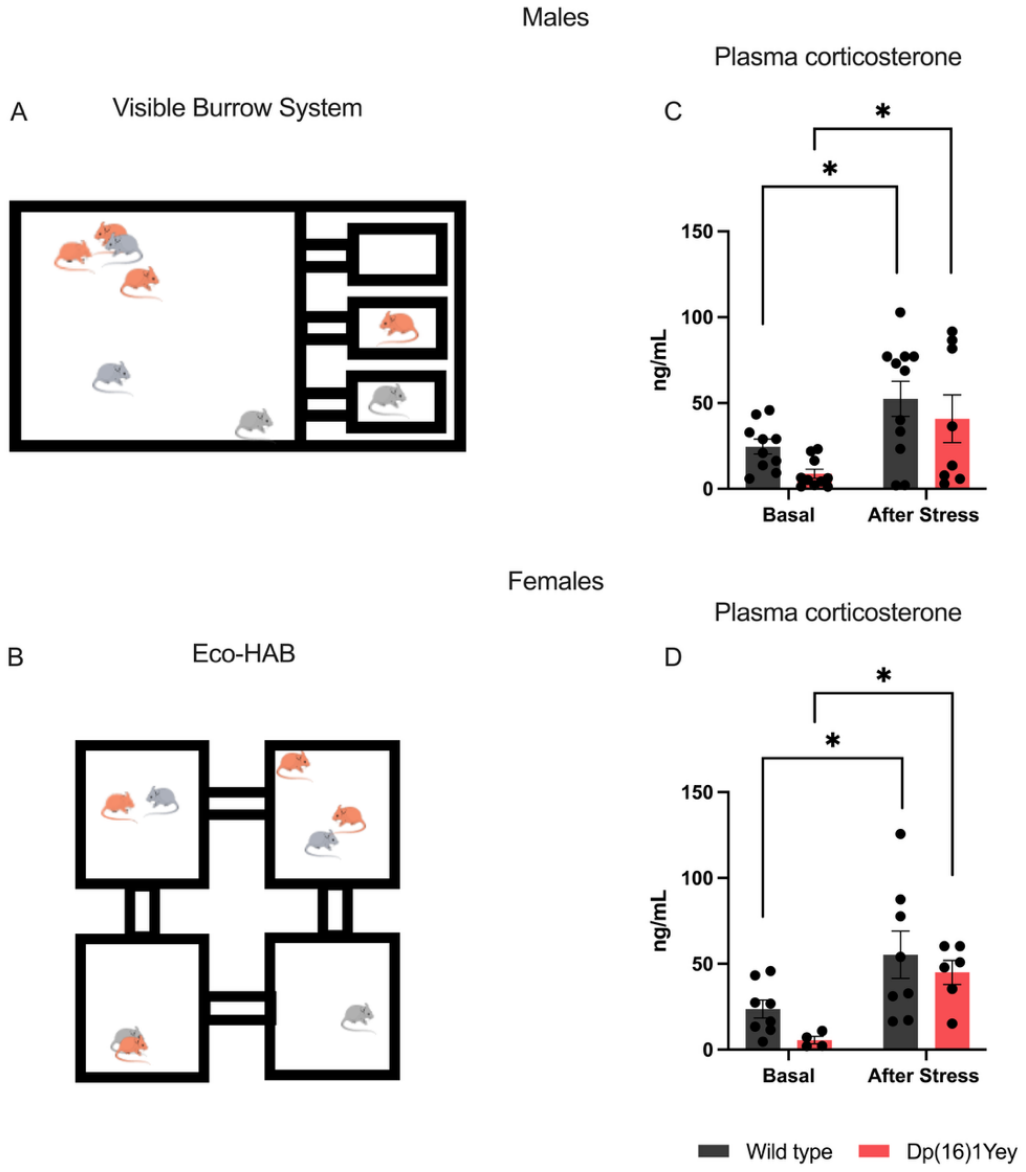
Social-stress paradigms and plasma corticosterone responses in WT and Dp16Yey mice. **(A)** Schematic representation of the visible burrow system (VBS) used for males and **(B)** the Eco-HAB used for females. Plasma corticosterone levels before and after stress are shown in males **(C)** and females **(D)**, in WT (black) and Dp16Yey mice (red). Data are shown as individual values with mean ± SEM. Longitudinal corticosterone measurements were analyzed using a mixed-effects restricted maximum likelihood model (REML) followed by Šídák’s multiple comparisons test. *p < 0.05 for within-group comparisons, before vs after stress. Sample sizes are reported in supplementary table 1.

To evaluate the physiological response to the stress paradigms, plasma corticosterone was measured before and after stress exposure. At baseline, average plasma corticosterone in males (**Figure 5C**) was 24.61 ng/mL for WT and 8.82 ng/mL for Dp16Yey; whereas in females (**Figure 5D**) mean levels were 23.69 ng/mL in WT and 5.620 ng/mL in Dp16Yey. Despite these numerical differences, we did not detect significant differences in basal corticosterone levels. Following social stress, corticosterone levels increased in both genotypes. In males (**Figure 5C**), mixed-effects analysis revealed a significant effect of stress exposure (F_1,35_ = 12.18, p = 0.0013), whereas no significant genotype effect (F_1,35_ = 2.558, p = 0.1187) or stress x genotype interaction (F_1,35_ = 0.05961, p = 0.8085) was detected. Post-hoc analysis revealed increased corticosterone after stress in both WT (52.41 ng/mL, p = 0.0437) and Dp16Yey (40.80 ng/mL, p = 0.0313). Similarly in females, the mixed-effects model showed a significant effect of stress (F_1,9_ = 20.49, p = 0.0014), but not genotype or interaction, with corticosterone increasing after stress in both WT (55.32 ng/mL, p = 0.0122) and Dp16Yey (45.03 ng/mL, p = 0.0282; **Figure 5D**). Thus, both paradigms induced an elevation in corticosterone levels in both genotypes.

We next evaluated whether social stress alone was sufficient to alter BW progression under control-diet (CD) conditions (**Figure 6A-D**). In males, stress did not significantly affect BW progression, whereas a significant genotype effect was maintained (F_1,26_ = 19.45, p = 0.0004; **Figure 6A**). Relative BW gain was also similar between the stressed and non-stressed groups (**Figure 6C**). At week 30, relative BW gain was 28.82% in WT controls and 18.08% in stressed WT mice; and 28.05% in Dp16Yey controls and 15.23% in stressed Dp16Yey mice. Despite these numerical differences, no significant stress effect on male BW progression was detected. In females, absolute BW progression was also similar between experimental groups (**Figure 6B**). However, analysis of relative BW gain revealed a significant effect of stress (F_1,16_ = 10.07, p = 0.0059; **Figure 6D**). Post-hoc analysis revealed lower relative BW gain in stressed WT females compared with non-stressed WT controls. By week 30, relative BW gain was 35.77% in WT-controls, 18.79% in stressed WT, and 30.5% in Dp16Yey-controls and 17.36% in stressed Dp16Yey mice. These findings suggest that social stress alone did not increase BW gain under CD in Dp16Yey.

**Figure 6.**
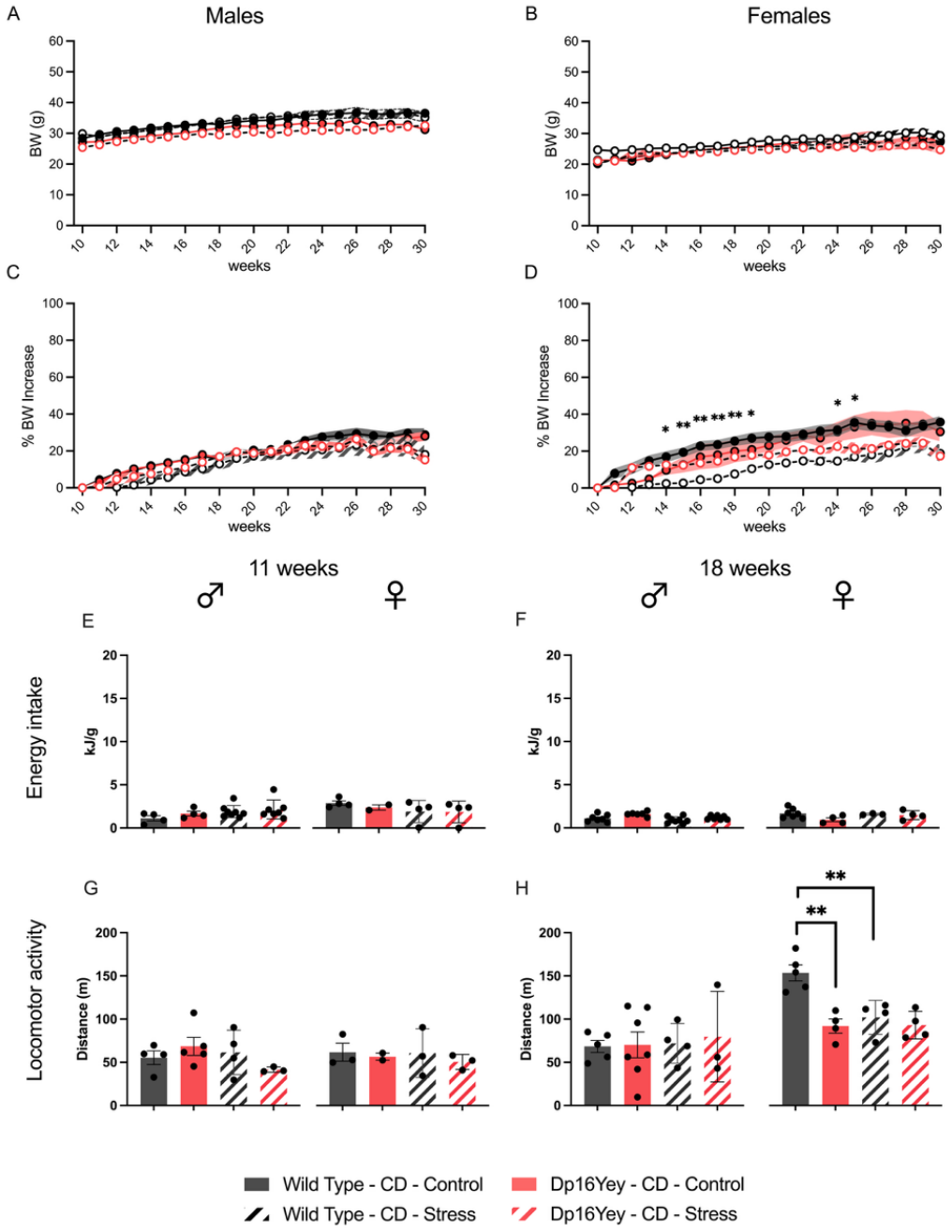
Body weight progression, energy intake, and locomotor activity in WT and Dp16Yey mice under control diet (CD) with or without stress. **(A-D)** Body weight (BW) progression in WT and Dp16Yey males **(A)** and females **(B)** and percentage BW change relative to week 10 in males **(C)** and females **(D)** under control diet (CD) with and without stress. Mice were exposed to stress at week 10 for 7 days (males in the VBS; females in the Eco-HAB). WT-control-CD mice are shown in black, WT-stress-CD in white, Dp16Yey-control-CD in red and Dp16Yey-stress-CD in red with a dashed pattern. Data are presented as mean (dots) ± SEM (shaded area). Statistical analysis was performed using three-way repeated measures ANOVA followed by Šídák’s multiple comparisons test: *p < 0.05, **p < 0.01 for WT-stress-CD vs WT-control-CD. **(E-F)** Energy intake and **(G-H)** spontaneous locomotor activity at weeks 11 **(E, G)** and 18 **(F, H)**. Data are shown as mean ± SEM. Due to data loss, sample sizes differed between energy-intake and locomotor-activity measurements (see supplementary table 1). Two-way ANOVA, followed by Tukey post-hoc analysis: *p < 0.05, **p < 0.01. For clarity, differences observed in Figure 3, although present, are not indicated.

Energy intake and spontaneous locomotor activity were assessed to determine whether changes in energy balance accompanied these BW responses (**Figure 6E-H**). At week 11, energy intake was not significantly affected in either of the sexes by genotype, stress or their interaction on energy intake (**Figure 6E**). At week 18, in males there were significant main effects of genotype (F_1,24_ = 9.196, p = 0.0057) and stress (F_1,24_ = 6.283, p = 0.0194), but no genotype x stress interaction. However, post-hoc analysis did not reveal significant pairwise differences. In females, energy intake remained similar across groups at week 18 (**Figure 6F**).

Male locomotor activity was not significantly affected by genotype or stress at weeks 11 or 18 (**Figure 6G, H**). In females, no significant effect on locomotor activity was detected at week 11 (**Figure 6G**); whereas at week 18, it was affected by genotype (F1,13 = 15.49, p = 0.0017), stress (F_1,13_ = 7.945, p = 0.0145), and their interaction (F_1,13_ = 8.572, p = 0.0118; **Figure 6H**). Post-hoc analysis revealed reduced activity in the stressed compared with non-stressed WT females (p = 0.0053), consistent with a stress-induced decrease in activity. No corresponding stress-dependent effects were observed in Dp16Yey females, although non-stressed Dp16Yey females showed lower locomotor activity than non-stressed WT females (p = 0.012). Overall, social stress under control-diet conditions did not generate a pattern of energy intake or locomotor activity associated with increased BW gain. Consistent with the longitudinal BW data, stress alone was therefore insufficient to enhance body-weight gain in Dp16Yey mice.

Our results indicated that neither obesogenic nor stress conditions alone produced a susceptibility to weight gain; therefore, we then examined whether social stress interacted with HFD to reveal a latent vulnerability that modified the BW progression.

In males, stress markedly altered the BW changes of Dp16Yey mice under HFD (**Figure 7A, C**). Analysis of absolute BW revealed a significant genotype effect (F_1,45_ = 18.13, p = 0.0001), and genotype x stress interaction (F_1,45_ = 4.920, p = 0.0316). At week 30, stressed Dp16Yey mice reached 42.98 g compared with 37.89 g in non-stressed Dp16Yey mice, whereas stressed and non-stressed WT mice reached 46.92 g and 47.53 g, respectively. When BW was normalized to week-10 baseline, the stress-dependent effect in Dp16Yey males became more evident (**Figure 7C**). Mixed-effects analysis revealed a significant effect of stress (F_1,45_ = 5.069, p = 0.0293) and a significant genotype x stress interaction (F_1,45_ = 4.829, p = 0.0332), but no overall genotype effect (F_1,45_ = 0.4193, p = 0.5206). At week 30, stressed Dp16Yey males showed an 83.46% BW increase compared with 51.42% in non-stressed Dp16Yey mice. In contrast, stressed and non-stressed WT mice showed increases of 85.60% and 75.92%, respectively. Thus, social stress largely overcame the attenuated HFD-induced BW response previously observed in Dp16Yey males.

**Figure 7.**
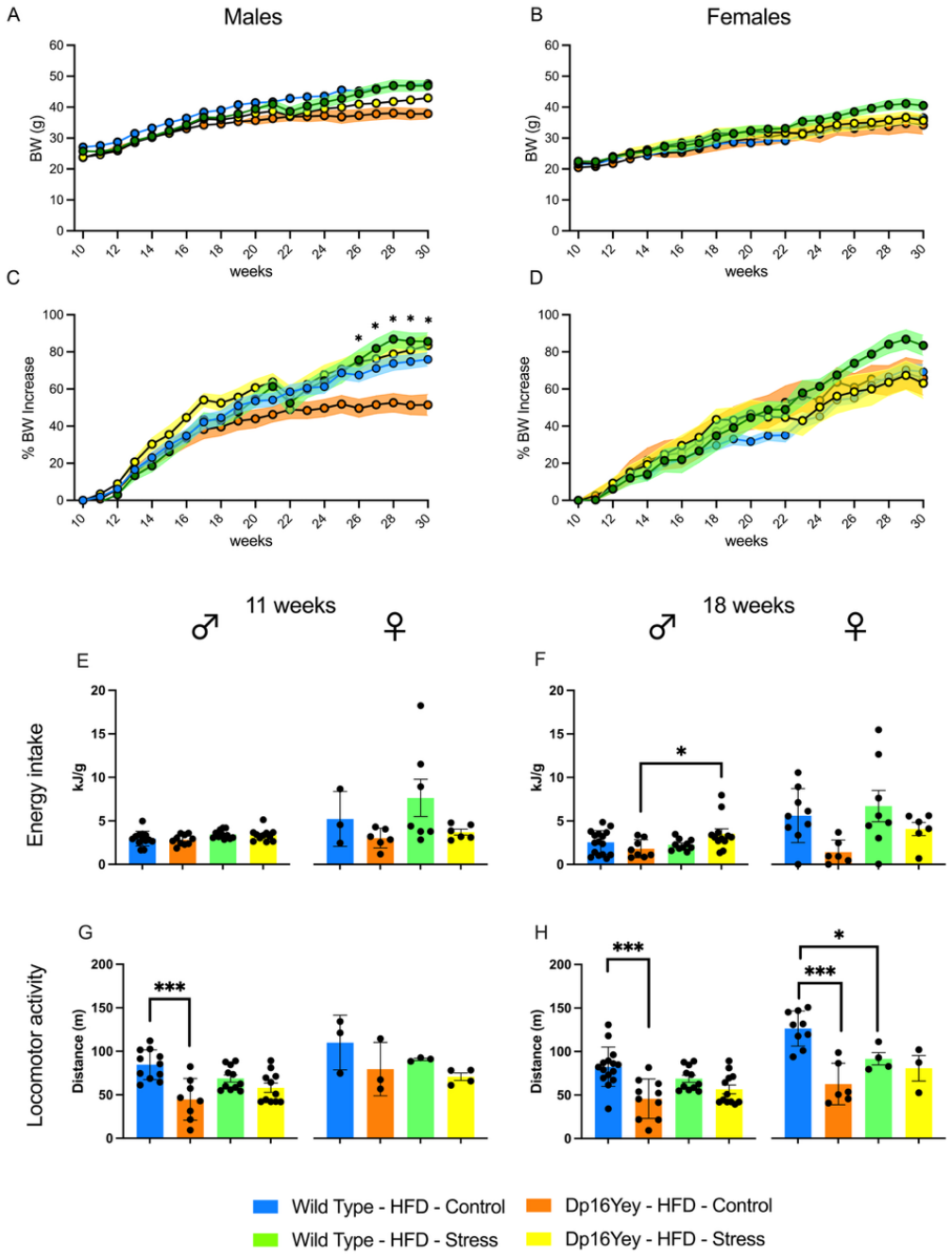
Body weight progression, energy intake and locomotor activity in WT and Dp16Yey mice, under HFD with or without social stress. **(A-D)** Body weight (BW) progression in WT and Dp16Yey males **(A)** and females **(B)** and percentage BW change relative to week 10 in males **(C)** and females **(D)** under control diet (CD) with and without stress. Mice were exposed to stress at week 10 for 7 days (males in the VBS; females in the Eco-HAB). WT-control-CD mice are shown in black, WT-stress-CD in white, Dp16Yey-control-CD in red and Dp16Yey-stress-CD in red with a dashed pattern. Data are presented as mean (dots) ± SEM (shaded area). Statistical analysis was performed using three-way repeated measures ANOVA followed by Šídák’s multiple comparisons test: *p < 0.05, **p < 0.01 for WT-stress-CD vs WT-control-CD. **(E-F)** Energy intake and **(G-H)** spontaneous locomotor activity at weeks 11 **(E, G)** and 18 **(F, H)**. Data are shown as mean ± SEM. Due to data loss, sample sizes differed between energy-intake and locomotor-activity measurements (see supplementary table 1). Two-way ANOVA followed by Tukey post-hoc analysis. *p < 0.05, **p < 0.01. For clarity, differences observed in Figure 4, although present, are not indicated.

In females, stress did not produce an increased BW progression upon HFD (**Figure 7B, D**). BW trajectories remained broadly similar between stressed and non-stressed Dp16Yey females, indicating that the stress-dependent enhancement of HFD-induced BW gain observed in males was not reproduced in females.

Energy intake was evaluated to determine whether altered caloric intake accompanied these BW changes. In males, at week 11, stress significantly affected energy intake (F_1,41_ = 6.262, p = 0.0164), whereas genotype and the genotype x stress interaction were not significant, and post-hoc analysis did not reveal pairwise differences between individual groups (**Figure 7E**). At week 18, energy intake increased upon stress and HFD with a significant stress x genotype interaction (F_1,43_ = 4.910, p = 0.032), while main effects of genotype and stress were not significant (**Figure 7F**). Post-hoc revealed higher energy intake in stressed than in non-stressed Dp16Yey-HFD males (p = 0.0458), but not in WT-HFD fed animals.

In females, stress did not modify energy intake under HFD. At week 11, there was a significant genotype effect (F_1,19_ = 6.596, p = 0.0188), whereas neither stress nor genotype x stress interaction was significant. No stress-dependent post-hoc differences were detected (**Figure 7E**). At week 18, energy intake was also similar between females, with a significant genotype effect (F_1,25_ = 7.199, p = 0.0127), but again no stress, nor genotype x stress interaction (**Figure 7F**). The absence of a stress-dependent increase in BW gain in females was accompanied by the absence of a clear stress-induced change in energy intake.

Regarding the locomotor activity (**Figure 7G, H**). In males, there was a significant genotype effect on locomotor activity at week 11 (F_1,37_ = 19.73, p < 0.0001), reflecting overall lower activity in Dp16Yey than in WT mice. A significant genotype x stress interaction was also detected (F_1,37_ = 6.633, p = 0.0141), whereas the effect of stress was not significant (F_1,37_ = 0.05178, p = 0.8213). Post-hoc analysis confirmed lower locomotor activity in non-stressed Dp16Yey-HFD mice compared with non-stressed WT-HFD mice (p = 0.0002) (**Figure 7G**). At week 18, locomotor activity was affected by genotype (F_1,44_ = 18.00, p = 0.0001) and genotype x stress effect (F_1,44_ = 4.56, p = 0.0382). Post-hoc revealed that non-stressed WT had higher locomotor activity than Dp16Yey (Tukey post-hoc, p = 0.0002; **Figure 7H**).

In females, locomotor activity was not significantly modified upon stress under HFD at week 11 (**Figure 7G**). At week 18, however, female locomotor activity showed a significant genotype effect (F_1,17_ = 17.60, p = 0.0006) and a significant genotype x stress interaction (F_1,17_ = 9.229, p = 0.0074), whereas the main effect of stress was not significant (F_1,17_ = 1.227, p = 0.2833; **Figure 7H**). Post-hoc analysis showed lower locomotor activity in non-stressed Dp16Yey-HFD females compared with non-stressed WT-HFD females (p < 0.0001). In addition, stress reduced locomotor activity in WT-HFD females (p = 0.0262), whereas no corresponding stress-dependent difference was detected in Dp16Yey females.

Altogether, these findings indicate that social stress, but only selectively under HFD, increases body weight gain in male Dp16Yey mice, but not in females. This effect is accompanied by increased energy intake at week 18, whereas changes in spontaneous locomotor activity do not parallel the additional BW gain.

Because longitudinal BW gain does not necessarily reflect body size-adjusted weight or adiposity, we calculated the Lee index at week 30 (**Table 1**) using the body weight and nose-to-anus length (**Figure 8**). The Lee index is a morphometric body-size adjusted measure, which is in general associated with adiposity (Simson & Gold, 1982). Body size was smaller in Dp16Yey in both sexes (unpaired t-test, males t = 3.076, p = 0.0032, females, t = 2.537, p = 0.0146; **Figure 8**). In males, the Lee index was affected by diet (F_1,72_ = 75.17, p < 0.0001), and genotype (F_1,72_ = 5.047, p = 0.0277), with a significant genotype x stress interaction (F_1,72_ = 6.757, p = 0.0113; **Table 1**).

**Figure 8.**
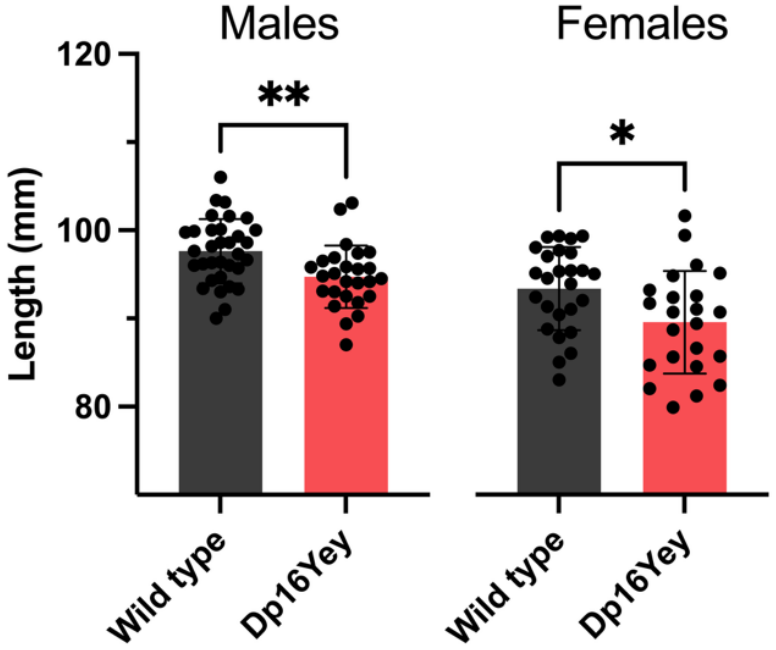
Body size in Dp16Yey and WT under CD or HFD, with or without social stress. Body size (mm) in males and females at 30 weeks of age, measuring nose-to-anus length. Data are presented as mean ± SEM; unpaired t-test *p < 0.05, **p < 0.01. Sample sizes are indicated in supplementary table 1.

Under CD, the Lee index was similar across genotypes and sexes. HFD increased the Lee index relative to CD in WT-control (p < 0.0001), WT-stress (p = 0.0001), Dp16Yey-control (p = 0.0273) and Dp16Yey-stress males (p = 0.0012). Under HFD, non-stressed Dp16Yey showed a lower Lee index than non-stressed WT (p = 0.0482). Importantly, the Lee index results did not fully reproduce the longitudinal BW phenotype.

Although stress markedly increased HFD-induced BW gain in Dp16Yey males, stressed Dp16Yey males did not show a correspondingly greater Lee index than non-stressed Dp16Yey males. Thus, the stress-dependent increase in BW should not be interpreted as direct evidence of a proportional increase in body size-adjusted adiposity.

In females, the Lee index was affected by diet (F_1,46_ = 35.01, p < 0.0001), with a significant diet x stress interaction (F1,46 = 11.26, p = 0.0016; **Table 1**). Under CD, there were no significant group differences. HFD increased the Lee index relative to CD in WT-control (p = 0.0351), WT-stress (p = 0.0006), and Dp16Yey-stress (p = 0.033). Among HFD-Dp16Yey females, stressed animals showed a higher Lee index than non-stressed animals (p = 0.0247). Again, this result differed from the longitudinal BW analysis, in which stress did not produce a clear increase in BW gain in Dp16Yey females.

Therefore, BW progression and the Lee index provide complementary but non-equivalent information: BW describes longitudinal changes in body mass, whereas the Lee index provides an endpoint measure of body weight relative to body length. Overall, HFD increased the Lee index in both sexes, but the Lee index changes did not fully parallel the stress-dependent BW trajectories. These findings indicate that social stress modifies body-weight regulation in Dp16Yey mice in a sex- and diet-dependent manner, but the observed BW changes should not be equated directly with changes in adiposity.

### Stress and HFD revealed alterations in glucose homeostasis in Dp16Yey mice

To assess glucose homeostasis, we performed an Oral Glucose Tolerance Test (OGTT) at week 20 and an Intraperitoneal Insulin Sensitivity Test (IPIST) at week 22, following established protocols (Ayala et al., 2010).

In males under CD, glucose levels in the OGTT were significantly affected by stress (three-way RM ANOVA, F_1, 24_ = 5.476, p = 0.0279), whereas neither genotype nor the genotype x stress interaction was significant. Post-hoc analysis showed that stressed Dp16Yey males had a lower increase in blood glucose compared with non-stressed Dp16Yey males at 15 min (p = 0.0041) and 30 min (p =0.0004; **Figure 9B**). In contrast, glucose levels during the IPIST were similar across CD groups and were not significantly affected by stress or genotype (**Figure 9E**). Upon HFD, the male OGTT response was significantly affected by the genotype (F_1, 44_ = 26.12, p < 0.0001) and stress (F_1, 44_ = 21.81, p <0.0001), whereas the interaction was not significant (**Figure 9C**). Stressed Dp16Yey mice showed a significantly greater increase in glucose levels than non-stressed Dp16Yey males at 60 min (p = 0.0042), and 90 min (p = 0.0093). They also showed a greater glucose increase than stressed WT at 60 min (p = 0.0006), 90 min (p = 0.0005), and 120 min (p = 0.0068). In WT-HFD males, stress was also associated with a significantly higher glucose increase than non-stressed WT at 30 min (p = 0289), and 60 min (p = 0.0166), as indicated in **fFigure 9C**. Thus, under HFD, stress was associated with a more sustained elevation of glucose above baseline, particularly in Dp16Yey males.

**Figure 9.**
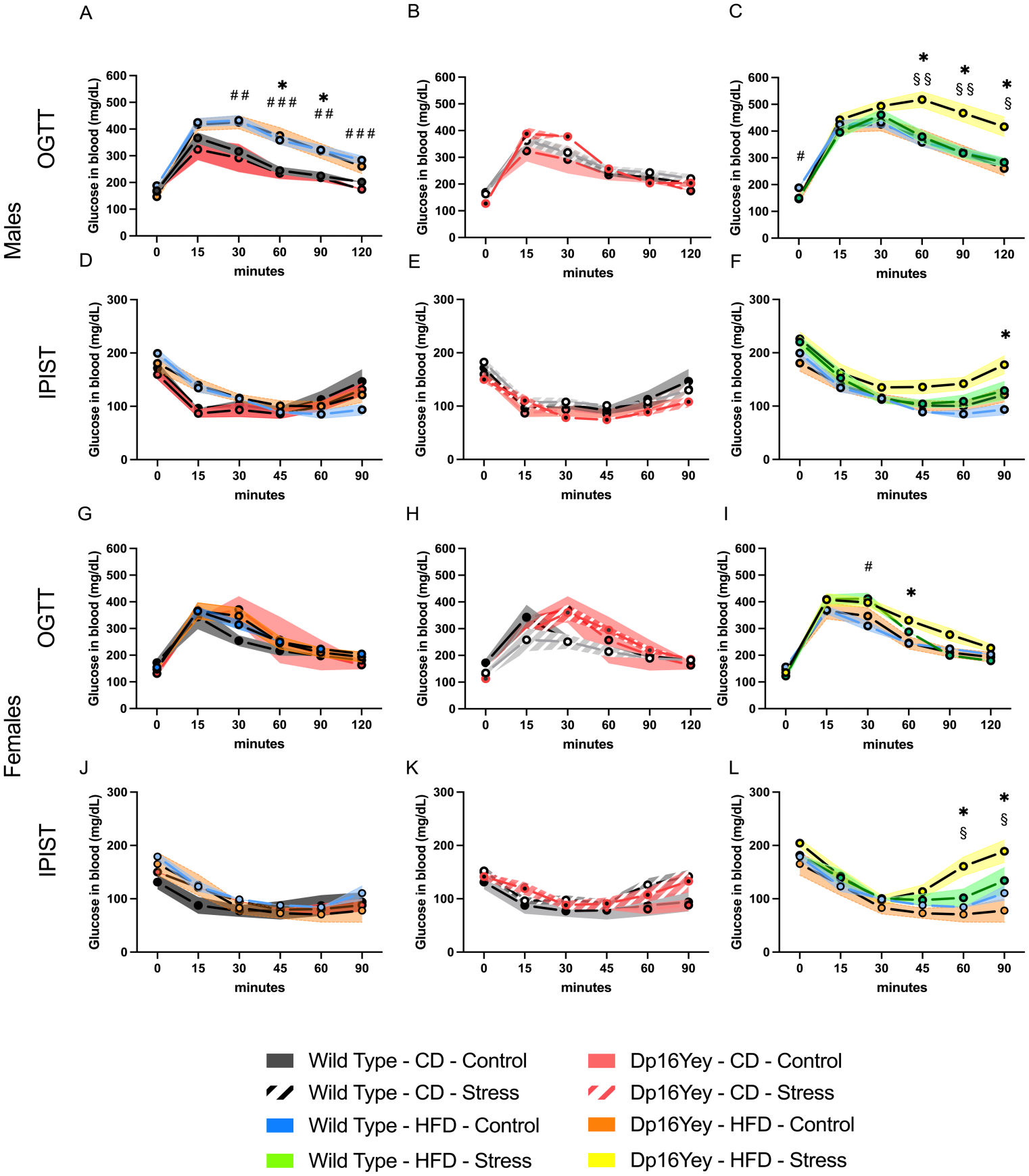
Oral glucose tolerance test (OGTT) and intraperitoneal insulin sensitivity test (IPIST) in WT and Dp16Yey mice. OGTT was performed at week 20 and IPIST at week 22. OGTT responses after 15 h of fasting in **(A-C)** males, and **(G-I)** females, comparing diet effect **(A, G)** and stress under CD **(B, H)** and HFD **(C, I)**. For OGTT, glucose values are expressed as mg/dL. Blood-glucose concentrations during IPIST after 4 h of fasting in **(D-F)** males and **(J-L)** females, comparing diet effect **(D, J)** and stress under CD **(E, K)** and HFD **(F, L)**. Data are shown as mean (dots) ± SEM (shaded area). Šídák’s multiple comparisons test was used for post-hoc analysis, after three-way repeated measures ANOVA. Symbols indicate the pairwise comparisons shown in the figure: between Dp16Yey, *p < 0.05, **p < 0.01, ***p < 0.001; between WT groups, #p < 0.05, ##p < 0.01, ###p < 0.001; Dp16Yey vs WT stressed, §p < 0.05, §§p < 0.01, §§§p < 0.001. Sample sizes are indicated in supplementary table 1.

In the male IPIST under HFD, stress significantly affected glucose levels (F_1, 44_ = 10.93, p = 0.0019), whereas neither genotype nor genotype x stress interaction was significant. Post-hoc analysis showed higher glucose levels in stressed than in non-stressed Dp16Yey-HFD males at 90 min (p = 0.0156; Figure 9F), indicating an altered glycemic response following insulin administration.

In females under CD, glucose levels in the OGTT were significantly affected by genotype (F_1, 10_ = 10.56, p = 0.0087; **Figure 9H**). Non-stressed Dp16Yey females showed a greater increase in blood glucose than non-stressed WT at 30 min (p = 0.0015), and stressed Dp16Yey females also showed a greater increase than stressed WT females at 30 min (p = 0.0064). In contrast, under CD, IPIST glucose recovery was not affected by stress or genotype (**Figure 9K**).

Upon HFD, the female OGTT response was significantly affected by stress (F_1,30_ = 9.858, p = 0.0038). Stressed Dp16Yey-HFD females showed a greater increase in blood glucose than non-stressed Dp16Yey-HFD females at 60 min (p = 0.0268). Similarly, stressed WT-HFD females had a greater increase in glucose than non-stressed WT-HFD females at 30 min (p = 0.0106) (**Figure 9I**).

In the female IPIST under HFD, glucose levels were affected by stress (F_1, 29_ = 10.81, p = 0.0027), with a significant genotype x stress interaction (F_1, 29_ = 4.262, p = 0.0480). Stressed Dp16Yey-HFD females showed higher glucose levels than non-stressed Dp16Yey-HFD at 60 min (p = 0.0106), and 90 min (p = 0.0203), and also higher levels than stressed WT-HFD females at 60 min (p = 0.0287), and 90 min (p = 0.0487; **Figure 9L**).

Overall, our results suggest that HFD and stress alter together glucose tolerance and the response to insulin, with several abnormalities becoming more evident in Dp16Yey mice under combined environmental challenge.

## Discussion

The present study shows that the body-weight regulation and glucose responses in Dp16Yey mice are strongly influenced by the environmental context. Based on the increased prevalence of obesity and metabolic dysfunction in DS (Aslam et al., 2022; Baksh et al., 2023; Gomis-González et al., 2026), we initially hypothesized that Dp16Yey would display increased weight gain, which would be further exacerbated by an obesogenic diet and social stress. This hypothesis was only partially supported. Dp16Yey did not show increased BW gain under control conditions, and HFD revealed a sex-dependent phenotype. Nevertheless, HFD disturbed glucose regulation in Dp16Yey, supporting the idea that metabolic abnormalities in this model can emerge independently of increased BW and may depend on environmental challenges.

Under control conditions, Dp16Yey mice did not exhibit increased body-weight gain. In fact, Dp16Yey males showed lower BW during juvenile development (from week 5 to 10) than WT males, whereas this difference was less pronounced in females. These observations are consistent with the developmental differences broadly described in DS models and in human trisomy 21 (Escorihuela et al., 1995; Ferrés et al., 2016; Colvin et al., 2023; Baumer et al., 2024). Because the BW of Dp16Yey already differed from that of WT before stress exposure, we calculated relative weight gain using week 10 as baseline. Under control conditions, relative BW progression was similar between Dp16Yey and WT in both sexes. Thus, the lower absolute BW of Dp16Yey males appears to reflect differences established during development rather than a reduced rate of adult BW gain. These findings suggest that Dp16Yey does not show an intrinsic tendency towards increased BW gain under control conditions, consistent with the limited obesity-like phenotype reported in several DS models (Sarver et al., 2023a, 2023b; Chen et al., 2026).

Exposure to HFD increased BW gain across genotypes and sexes, but the magnitude of the response was sex- and genotype-dependent. In males, Dp16Yey mice showed an attenuated HFD-associated BW response compared to WT. This is consistent with previous findings in several DS mouse models, including Ts65Dn, TcMAC21, and Dp16Yey mice (Fructuoso et al., 2018; Sarver et al., 2023a, 2023b; Chen et al., 2026). For instance, direct measurements of energy balance by calorimetry revealed a hypermetabolic phenotype in TcMAC21 (Sarver et al., 2023a), which explains the attenuated weight increase. Even so, this approach relating energy balance and calorimetry failed in Dp16Yey, probably because stress was not considered a driver of latent metabolic alterations (Chen et al., 2026). Our findings suggest that increased dosage of HSA21-orthologous genes in DS models does not necessarily translate into enhanced susceptibility to diet-induced BW gain and may instead alter the physiological mechanisms that regulate energy balance under obesogenic conditions. The fact that this attenuated response was more evident in males, whereas females showed a BW response closer to that of WT females, further indicates that the consequences of triplication are sex dependent. This may be relevant to previously reported sex differences in body composition and BMI in individuals with DS (Moreau et al., 2021; Aslam et al., 2022), although direct extrapolation from mouse BW trajectories to human obesity should be made cautiously.

The most striking finding emerged when social stress preceded HFD exposure. Stress did not increase BW gain under CD conditions, indicating that social stress alone was not sufficient to generate the phenotype. However, in males subsequently exposed to HFD, prior VBS markedly modified the Dp16Yey response and overcame the attenuated HFD-associated BW gain observed in non-stressed Dp16Yey mice. This was not reproduced to the same extent in females. After stress and HFD, they did not show a comparable enhancement of relative BW gain. Thus, despite these sex differences, this interaction suggests that Dp16Yey mice are not simply resistant to diet-induced BW gain. The fact that social stress did not increase BW in control conditions but markedly enhanced the response to HFD in Dp16Yey males suggests that stress is a plausible environmental modifier of obesity vulnerability in DS. This is consistent with previous work showing that psychosocial stress can promote obesity (Tomiyama, 2019; Steptoe & Frank, 2023; Hryhorczuk et al., 2013; Hill et al., 2022), particularly in susceptible individuals (Bose et al., 2009; van der Valk et al., 2018). Obesity in DS has been mainly associated with reduced exercise or sleep apnea, and DS inherent comorbidities. However, direct evidence that psychosocial stress specifically drives obesity in people with DS remains limited.

The sex dependence of the stress response should also be interpreted with caution because males and females were exposed to different social paradigms. The VBS was used in males, and the Eco-HAB in females; therefore, the apparent sex difference could reflect biological sex, paradigm-specific effects, or an interaction between both. Even so, our findings indicate that the consequences of social stress are not uniform across experimental contexts. Our data support the idea that prior social stress can substantially modify the response to an obesogenic diet in Dp16Yey males, but not that it is a general driver of weight gain. This may help explain why HFD alone does not consistently reproduce increased BW gain in DS mouse models. Yet, whether psychosocial stress contributes similarly to obesity risk in individuals with DS remains to be established.

Regarding the Lee index, males and females displayed opposite patterns. Stress did not clearly enhance body-size-adjusted weight gain under HFD in males despite the increase in BW, yet stressed Dp16Yey females showed a higher Lee index than non-stressed Dp16Yey females. Thus, in both sexes, the Lee index and BW trajectories were partially dissociated. This discordance between longitudinal BW gain and the endpoint Lee index highlights that the two measurements provide complementary but non-equivalent information. The Lee index adjusts BW for body length but is not a direct measure of adiposity, and its increase in females cannot be taken as evidence that their lack of increased BW gain was simply explained by a smaller body size. Likewise, in males, the marked stress-associated increase in HFD-induced BW gain was not accompanied by a proportional increase in the Lee index. Of note, that body-size adjustment with the Lee index was only evaluated at week 30, so we could not determine whether differences in body-size-adjusted weight were already present before stress or dietary intervention or how this parameter changed over time. Thus, the stress-dependent BW phenotype should not be equated directly with increased adiposity. This distinction is particularly important because body-composition measurements were not available. Nonetheless, the Lee index has been criticized for its lack of sensitivity to noticeable weight changes (Rogers & Webb, 1980; Mandarim-de-Lacerda et al., 2021).

More significantly, BW and glucose regulation did not evolve in parallel. Under control conditions, Dp16Yey males did not present a clear alteration in the OGTT response compared to WT. HFD altered the glucose response only in males in both genotypes. Remarkably, this effect was also evident in Dp16Yey despite their attenuated BW gain compared to WT mice. Thus, lower BW gain did not confer protection against alterations in glucose handling in male Dp16Yey. Social stress further highlighted this dissociation within the diet intervention. Under CD conditions, stress did not modify the glucose response in the OGTT in any of the genotypes. In contrast, when prior stress was combined with HFD, Dp16Yey males showed a more sustained increase in blood glucose above baseline, which occurred together with the marked increase in BW gain observed under this condition. Females showed a different pattern. Under CD, Dp16Yey females did not display altered OGTT response compared to WT mice, despite showing similar BW gain. When exposed to HFD, Dp16Yey females gained a similar amount of weight to WT females, but this was not accompanied by a clear additional worsening of their OGTT response relative to CD conditions. Social stress further aggravated glucose regulation upon HFD, with stressed Dp16Yey females showing a greater increase in blood glucose in the OGTT than non-stressed Dp16Yey females, and this occurred without a corresponding stress-induced increase in BW gain.

Alterations in the IPIST were also detected under combined stress and HFD. In males under HFD, stress significantly affected glucose levels during the IPIST, although neither genotype nor the stress x genotype interaction was significant. In females, the effect was clearer, with a significant effect of stress and a genotype x stress interaction. These findings indicate that the stress experienced at week 10 altered the glycemic response to exogenous insulin under HFD, particularly in Dp16Yey females, and it lasted for weeks. However, because circulating insulin concentrations or more direct measurements of insulin action were not assessed, these results should not be interpreted as direct evidence of insulin resistance. Worth mentioning, the IPIST was performed after a 4-h fast, whereas the OGTT followed a 15-h fast. Therefore, basal glucose levels and the subsequent glycemic responses obtained in the two tests reflect different physiological conditions and should not be directly compared.

Taken together, these findings indicate that BW and glucose regulation do not change in parallel in Dp16Yey mice. In males, diet altered the OGTT response within attenuated increased BW gain when compared to WT; whereas stress, only under HFD, was associated with a more sustained glucose response along with the increase in BW gain. In females, glucose regulation was modified by prior stress under HFD, despite the absence of a comparable stress-dependent increase in BW. However, previous findings in Dp16Yey reported alterations in glucose response also under chow diet in both sexes, in some cases without increased BW (Tolu et al., 2025; Chen et al., 2026). The lack of a further effect in OGTT response upon CD may be due to a reduced sample size, in addition to a different experimental design. Thus, glucose-related abnormalities can emerge without increased BW and seem to depend on the interaction between genotype, diet, stress, and sex. This dissociation is important because obesity is a major contributor to metabolic dysfunction and type 2 diabetes risk (Klein et al., 2022), but it is not the only determinant. In DS, diabetes risk cannot always be explained by BMI alone, and it can occur at ages at which the average BMI is not maximal (Aslam et al., 2022). Our results are consistent with these findings, as Dp16Yey mice showed altered glucose regulation in several conditions in which increased BW was absent. Therefore, our data suggest that additional genetic and environmental factors may contribute to metabolic vulnerability in DS.

Another important aspect that should be pointed out is the temporal separation between the social stress exposure and the later metabolic assessments. The VBS and the Eco-HAB were performed at week 10, whereas the OGTT and IPIST were carried out several weeks later. The fact that differences in glucose regulation were still detectable at these later time points suggests that a relatively brief social challenge may have longer-lasting consequences for subsequent metabolic adaptation. However, the present study does not demonstrate that the stress response itself remained persistently activated throughout this period. A more cautious interpretation is that prior stress modified the physiological state of the animals or their later response to dietary and metabolic challenge. In fact, corticosterone levels do not completely explain these effects. Social challenge increased corticosterone in both WT and Dp16Yey mice, indicating that both paradigms were physiologically salient. Basal corticosterone levels were comparable to those previously observed in the literature under CD (Chen et al., 2026); however, those works did not evaluate the stress response. Nevertheless, in the study by Chen et al. (2026), corticosterone did not change upon HFD and weight gain. Also, our data do not support an exaggerated glucocorticoid response in Dp16Yey compared with WT mice. This is relevant in the context of DS, where cortisol measures have not consistently predicted adiposity (Pitchford et al., 2019). Thus, corticosterone levels (measured systemically at the time of physiological stress) cannot directly explain BW and glucose phenotypes. However, due to the highly dynamic and pulsatile nature of the system, altered glucocorticoid regulation cannot be excluded. Furthermore, additional stress-responsive mechanisms may be involved, including autonomic, neuroendocrine, and central neural circuits involved in energy balance and glucose regulation.

Overall, our results suggest that the triplication of orthologous HSA21 genes alters the capacity to adapt to environmental challenges. A clear example was observed in Dp16Yey males, in which prior social stress substantially changed the response to subsequent HFD exposure. At the same time, the dissociation between BW and glucose responses, especially in males, indicates that metabolic vulnerability cannot be deduced from the BW. The persistence of glucose alterations weeks after stress exposure further indicates that a stressful social experience can long modify metabolic responses, although the mechanisms for these alterations have not yet been disentangled. Since corticosterone measurements did not fully parallel the metabolic phenotype, other neuroendocrine, autonomic, or central stress-responsive pathways may contribute, as we recently proposed (Musoles et al., 2026). Our findings therefore identify stress as an important environmental context that can influence metabolic homeostasis in Dp16Yey mice, while also highlighting several constraints that could mask the mechanistic interpretation of these effects.

### Limitations of our work

First, sample sizes were modest, particularly under CD conditions, which limited the statistical power to detect smaller effects and interactions. Therefore, numerical differences that did not reach statistical significance should be interpreted with caution.

Second, the use of two different stress paradigms (VBS for males, Eco-HAB for females) complicates a direct comparison between both sexes, since the observed sex differences could reflect the paradigm choice rather than an actual sex-dependent effect, as other authors have observed in models and in DS (Chen et al., 2026; Moreau et al., 2021; Aslam et al., 2022). Moreover, in the Eco-HAB, females carried an RFID, and this intervention could have affected their BW progression.

Third, the assessment of the physiological stress response was also limited. Corticosterone was measured only before and after stress exposure, which does not allow the characterization of possible oscillations in the stress response. Consequently, although corticosterone increased following the social challenge, we cannot determine whether alterations in stress-related physiology persisted during the subsequent weeks in which BW and glucose responses were assessed. In addition, we could not quantify the social interactions and hierarchy occurring during the VBS or Eco-HAB. We therefore cannot determine whether individual differences in dominance, subordination, or specific social behaviors contributed to the later metabolic responses. Corticosterone levels cannot completely account for social rank or the individual experience of social stress (Herman & Tamashiro, 2017; Hardy et al., 2002).

Fourth, greater BW differences were detected in the last weeks of the experimental pipeline, whereas energy intake and locomotor activity were measured at earlier time points, closer to the stress exposure. Thus, these measurements cannot be directly related to the later increase in BW observed in stressed animals compared with non-stressed Dp16Yey mice. Additional approaches, including indirect calorimetry, would be required to determine whether changes in energy expenditure contributed to this phenotype (Speakman, 2013), since previous work in Dp16Yey did not evaluate stress as a factor influencing energy balance (Chen et al., 2026).

## Conclusion

In our experimental condition, the Dp16Yey model does not fully reproduce the obesity phenotype observed in individuals with DS, suggesting that increased dosage of genes orthologous to chromosome 21 is not sufficient to produce an obesity-like phenotype. However, it reveals an important context-dependent metabolic vulnerability that cannot be inferred from BW alone, as indicated by the dissociation between BW and glucose regulation. This may be relevant for other metabolic comorbidities associated with DS, including hepatic dysfunction (Dunn et al., 2026).

Triplicated gene dosage appears to modify the response to environmental challenges such as HFD and prior social stress. Although the present data do not demonstrate that psychosocial stress drives obesity in DS, they support its consideration as a potential modifier of metabolic risk. The long-lasting consequences of stress exposure on BW and glucose regulation cannot be explained solely by by snapshot measurement of systemic corticosterone levels, suggesting that other stress-related mechanisms may also be involved.

In summary, these results support a model in which trisomy does not determine an obesity-like phenotype but, instead, generates an environmental-dependent susceptibility. The interaction between the triplicated genes, psychosocial stress, and an obesogenic diet may reveal alterations in weight regulation and glucose homeostasis, contributing to additional comorbidities associated with DS. Thus, Dp16Yey may be especially useful for investigating how gene dosage interacts with environmental factors to shape metabolic susceptibility, even if it does not reproduce overt obesity itself.

## Acknowledgements

We wish to thank the PRBB animal facility personnel for their dedication during the project and the GO-DS 21 consortium for constant meetings and discussions. This paper was typeset with the bioRxiv word template by @Chrelli: www.github.com/chrelli/bioRxiv-word-template

## Author contributions

M.D., Y.H. and L.C. conceptualized the study and acquired and administered the funding; M.D., Y.H., L.C., M.M. and P.C. supervised the project; M.D. and L.C. offered the resources; J.L.M., M.M. and C.P.T. proceeded with the methodology; data curation and visualization: J.L.M., C.P.T., P.C., M.M. and M.D.; formal analysis: J.L.M., P.C, M.M.; writing - original draft: J.L.M. and M.D.; writing – reviewing and editing: J.L.M., P.C. and M.D.

## Annex 1: GO-DS 21 Consortium

Yann Herault, Veronique Brault, Arnaud Duchon, Nicolas Torquet *Université de Strasbourg, CNRS, INSERM, PHEN-ICS, CELPHEDIA, UAR2062, US66, 1 rue Laurent Fries, 67404 Illkirch cedex, France Université de Strasbourg, CNRS, INSERM, Institut de Génétique et de Biologie Moléculaire et Cellulaire (IGBMC), Department of Translational Medicine and Neurogenetics, 1 rue Laurent Fries, 67404 Illkirch-Graffenstaden, France*.

Andre Strydom

*Institute of Psychiatry, Psychology, and Neuroscience, King’s College London, London, UK*.

*South London and Maudsley NHS Foundation Trust, London, UK. The LonDowns Consortium, London, UK*.

Li Chan

*Centre for Endocrinology, William Harvey Research Institute, Barts and the London School of Medicine, Queen Mary, University of London, Charterhouse Square, London, UK*.

Marie-Claude Potier

*Paris Brain Institute, ICM, Pitié-Salpêtrière Hospital, Paris, France*.

Johannes Beckers

*Institute of Experimental Genetics, Helmholtz Zentrum München – German Research Center for Environmental Health, Ingolstaedter Landstr. 1, 85764 Neuherberg, Germany*.

*German Center for Diabetes Research (DZD), Ingolstaedter Landstr. 1, 85764 Neuherberg, Germany*.

*Chair of Experimental Genetics, School of Life Sciences Weihenstephan, Technische Universität München, Alte Akademie 8, 85354 Freising, Germany*.

Pietro Liò

*Department of Computer Science and Technology, University of Cambridge, Cambridge, UK*.

Mara Dierssen, Maria Martinez de Lagran, Juan Luis Musoles Lleó, Nicola Lorenzon,

*Centre for Genomic Regulation (CRG), The Barcelona Institute of Science and Technology, Barcelona, Spain*.

*Universitat Pompeu Fabra (UPF), Barcelona, Spain*.

*Centro de Investigación Biomédica en Red de Enfermedades Raras (CIBERER), Barcelona, Spain*

## Supplementary materials

**Table S1:** Sample sizes used across experiments.

| **Figure** | **Male: WT-CD-Con-trol** | **Male: Dp16Yey-CD-Control** | **Male: WT-CD-Stress** | **Male: Dp16Yey-CD-Stress** | **Male: WT-HFD-Con-trol** | **Male: Dp16Yey-HFD-Control** | **Male: WT-HFD-Stress** | **Male: Dp16Yey-HFD-Stress** | **Female: WT-CD-Con-trol** | **Female: Dp16Yey-CD-Control** | **Female: WT-CD-Stress** | **Female: Dp16Yey-CD-Stress** | **Female: WT-HFD-Control** | **Female: Dp16Yey-HFD-Control** | **Female: WT-HFD-Stress** | **Female: Dp16Yey-HFD-Stress** |
|---|---|---|---|---|---|---|---|---|---|---|---|---|---|---|---|---|
| **Figure 2 A, B: BW 5–10 weeks** | 45 | 35 | - | - | - | - | - | - | 31 | 21 | - | - | - | - | - | - |
| **Figure 2 C: Energy intake CD no stress — 9 weeks** | 60 | 45 | - | - | - | - | - | - | 38 | 31 | - | - | - | - | - | - |
| **Figure 2 D:Locomotor ac-tivity CD no stress — 9 weeks** | 42 | 34 | - | - | - | - | - | - | 28 | 20 | - | - | - | - | - | - |
| **Figure 3 A-D: BW CD no stress** | 7 | 6 | - | - | - | - | - | - | 8 | 4 | - | - | - | - | - | - |
| **Figure 3 E: Energy intake CD no stress — 11 weeks** | 4 | 5 | - | - | - | - | - | - | 3 | 2 | - | - | - | - | - | - |
| **Figure 3 F: Energy intake CD no stress — 18 weeks** | 7 | 6 | - | - | - | - | - | - | 7 | 4 | - | - | - | - | - | - |
| **Figure 3 G: Locomotor ac-tivity CD no stress — 11 weeks** | 4 | 5 | - | - | - | - | - | - | 3 | 2 | - | - | - | - | - | - |
| **Figure 3 H: Locomotor ac-tivity CD no stress — 18 weeks** | 5 | 7 | - | - | - | - | - | - | 5 | 4 | - | - | - | - | - | - |
| **Figure 4 A-D: BW HFD-CD no stress** | 7 | 6 | - | - | 17 | 10 | - | - | 8 | 4 | - | - | 11 | 7 | - | - |
| **Figure 4 E: Energy intake CD-HFD no stress — 11 weeks** | 4 | 5 | - | - | 13 | 10 | - | - | 3 | 2 | - | - | 4 | 6 | - | - |
| **Figure 4 F: Energy intake CD-HFD no stress — 18 weeks** | 7 | 6 | - | - | 16 | 8 | - | - | 7 | 4 | - | - | 9 | 6 | - | - |
| **Figure 4 G: Locomotor ac-tivity CD-HFD no stress — 11 weeks** | 4 | 5 | - | - | 11 | 8 | - | - | 3 | 2 | - | - | 3 | 3 | - | - |
| **Figure 4 H: Locomotor ac-tivity CD-HFD no stress — 18 weeks** | 5 | 7 | - | - | 15 | 10 | - | - | 5 | 4 | - | - | 9 | 6 | - | - |
| **Figure 5: Plasma corticos-terone** | - | - | 11 | 8 | - | - | - | - | - | - | 8 | 8 | - | - | - | - |
| **Figure 6 A-D: BW CD stress** | 9 | 6 | 8 | 7 | - | - | - | - | 8 | 4 | 4 | 4 | - | - | - | - |
| **Figure 6 E: Energy intake CD stress — 11 weeks** | 4 | 5 | 8 | 7 | - | - | - | - | 3 | 2 | 4 | 4 | - | - | - | - |
| **Figure 6 F: Energy intake CD stress — 18 weeks** | 7 | 6 | 8 | 7 | - | - | - | - | 7 | 4 | 3 | 4 | - | - | - | - |
| **Figure 6 G: Locomotor ac-tivity CD stress — 11 weeks** | 4 | 5 | 4 | 3 | - | - | - | - | 3 | 2 | 3 | 3 | - | - | - | - |
| **Figure 6 H: Locomotor ac-tivity CD stress — 18 weeks** | 5 | 7 | 4 | 3 | - | - | - | - | 5 | 4 | 4 | 4 | - | - | - | - |
| **Figure 7 A-D: BW HFD stress** | - | - | - | - | 17 | 10 | 11 | 12 | - | - | - | - | 11 | 7 | 8 | 8 |
| **Figure 7 E: Energy intake HFD stress — 11 weeks** | - | - | - | - | 12 | 10 | 11 | 11 | - | - | - | - | 4 | 4 | 7 | 6 |
| **Figure 7 F: Energy intake HFD stress — 18 weeks** | - | - | - | - | 16 | 8 | 10 | 12 | - | - | - | - | 9 | 6 | 8 | 6 |
| **Figure 7 G: Locomotor ac-tivity HFD stress — 11 weeks** | - | - | - | - | 11 | 8 | 11 | 11 | - | - | - | - | 3 | 3 | 3 | 4 |
| **Figure 7 H: Locomotor ac-tivity HFD stress — 18 weeks** | - | - | - | - | 11 | 12 | 15 | 10 | - | - | - | - | 8 | 6 | 4 | 3 |
| **Figure 8: Body size** | 33 | 26 | - | - | - | - | - | - | 26 | 23 | - | - | - | - | - | - |
| **Table 1: Lee index** | 9 | 6 | 8 | 7 | 17 | 9 | 11 | 12 | 8 | 4 | 4 | 4 | 8 | 7 | 11 | 8 |
| **Figure 9 A-C, G-I: OGTT** | 9 | 4 | 8 | 7 | 17 | 10 | 11 | 12 | 4 | 2 | 4 | 4 | 11 | 7 | 8 | 8 |
| **Figure 9 D-F, J-L: IPIST** | 8 | 4 | 7 | 7 | 11 | 10 | 8 | 8 | 4 | 4 | 4 | 4 | 11 | 6 | 8 | 8 |

